# Design of controllable protein function with SwitchCraft

**DOI:** 10.64898/2026.12.22.775900

**Authors:** Mihir Bafna, Bowen Jing, Mo Guo, Heyuan Michael Ni, Asa Laskie, Daniel J. Diaz, Adam Klivans, Bryan D. Bryson, Y. Jessie Zhang, Bonnie Berger

## Abstract

Natural proteins exhibit diverse functions, continuously modulated by molecular interactions, yet computational protein design has largely focused on single-state, constitutively active proteins. Here, we introduce SwitchCraft, a framework for designing ligand-modulated protein functions by jointly optimizing a shared sequence across multiple molecular states. We evaluate SwitchCraft through a computational motif-scaffolding benchmark, designing positive and negative allostery by preserving or disrupting target motifs upon ligand binding across diverse molecular effectors. We then experimentally demonstrate three forms of functional modulation with fewer than 15 designs assayed in each setting: *de novo* zinc-dependent PD-L1 binding, calcium-dependent regulation of T4 lysozyme, and ATP- and SAM-responsive fluorescent proteins constructed by coupling *de novo* designed conformational switches to cpGFP reporters, without relying on naturally occurring ligand-responsive scaffolds. Together, these results establish a versatile approach to designing controllable protein functions and suggest a path toward programming increasingly complex molecular behaviors.

## Introduction

Natural proteins modulate their function in response to ligand binding, driving complex biological processes including cellular signaling, allosteric enzyme control, and gene regulation (Monod et al., 1965; Perutz, 1970; Hoeflich and Ikura, 2002; Changeux and Edelstein, 2005). The ability to rationally design such behavior *de novo* or in engineered proteins would transform synthetic biology, protein engineering, and the discovery of targeted therapeutics. However, current experimental methods for designing or engineering proteins with ligand-modulated behavior can be laborious and time-consuming. These approaches often require expert-guided selection and recombination of existing regulatory domains through trial and error, followed by extensive screening or directed evolution campaigns (Guntas et al., 2005; Ostermeier, 2005; Wolf et al., 2025). Such approaches limit the design space of controllable protein functions and the ease with which such proteins can be developed for downstream applications.

Recently, generative models have emerged as a compelling approach for computational protein design, requiring significantly less experimental effort and attaining higher success rates than traditional workflows. In particular, methods such as RFdiffusion and BindCraft, based on structure prediction networks, have enabled the routine design of *de novo* binders against novel targets (Watson et al., 2023; Pacesa et al., 2025); similar techniques have shown initial promise in *de novo* enzyme design (Lauko et al., 2025; Ahern et al., 2025; Butcher et al., 2026). However, these methods produce constitutively active proteins and cannot easily design ligand-induced activation or deactivation. This limitation is by construction, as existing models typically focus on refining a single structure that corresponds to the desired function; whereas ligand modulation involves conformational change between two or more distinct structures. Recent approaches have also enabled the design of conformationally dynamic proteins, but have relied on predefined structural states, manually specified switching mechanisms, or existing ligand-binding scaffolds (Pillai et al., 2024; Cross et al., 2024; Guo et al., 2025). Such hand-crafted protocols have introduced modulatory control into individual designs, but fall short of a general framework allowing for arbitrary ligands and functional specifications as part of the design prompt.

A key challenge in extending deep learning-based design to controllable protein functions is the scarcity of proteins with fully characterized ligand modulation. Indeed, even the presence or absence of allosteric binding sites is not known with certainty for most structurally resolved proteins (Xiao et al., 2023; He et al., 2024). This lack of labeled data makes it challenging to train a network on structural descriptions of desired ligand modulatory behavior. Instead, we hypothesized that repurposing existing structure-based deep learning models to reason about state-switching behavior at inference-time could be a more tractable approach. In particular, recent co-folding models such as AlphaFold3 can predict the structure of protein-ligand interactions and, in certain cases, ligand-induced conformational changes (Abramson et al., 2024; Lazou et al., 2026; Bifsa et al., 2026). We wondered if such models could be leveraged to design or engineer proteins to modulate their function based on ligand binding.

We introduce SwitchCraft, a deep learning method that realizes this approach. Given an input ligand and a structural description of the desired protein function (e.g., functional motif or binding target) across specified molecular states, SwitchCraft designs a protein sequence whose function is switched on or off by ligand binding, without requiring a prespecified binding site or mechanism of ligand modulation. We show that our approach can generate proteins predicted to be modulated by small molecule, ionic, and macromolecular ligands. We then demonstrate the ability to design or engineer ligand modulation in three experimental settings, controlling binding, enzymatic, and fluorescent activity, without using any existing conformational changes as starting points. In each case, we obtained functional and ligand-modulated proteins by screening around 10 designs, orders of magnitude fewer than traditional experimental campaigns. In the first two cases, our model successfully introduces ligand dependency directly into functional domains, advancing beyond the prevailing paradigm of inserting bulky regulatory domains. These results mark an important advance in the computational design of controllable protein functions and suggest that deep learning can access significantly more complex design specifications than have been heretofore explored.

## Results

### A design protocol for ligand-modulated proteins

The SwitchCraft design protocol builds on techniques for protein binder design that optimize protein sequences under a structure prediction loss (Pacesa et al., 2025; Cho et al., 2025). While these techniques refine a single structure over design iterations, we reasoned that the ability of co-folding models to predict different structures in the context of bound molecules could be repurposed to design state-switching proteins. In particular, co-folding a sequence in two states that differ in the presence or absence of an effector molecule (i.e. *apo* and *holo* states) allow for probing and optimizing the predicted effect of ligand modulation.

Concretely, the SwitchCraft design protocol begins with a specification of the *apo* and *holo* states and a set of loss functions that describe the desired function and ligand modulation. In each design iteration, we apply losses to promote the desired function in one state, and complementary losses to suppress the function or promote a conformational change in the other state. We then backpropagate through both co-folding predictions and update a shared sequence representation to satisfy the combined loss (Methods). This process can be viewed as two structural design trajectories, differing in the presence of the effector molecule, coupled to a shared sequence trajectory. Hence, our procedure overcomes the restriction to single-structure design inherent to most *de novo* design methods (Fig. 1).

**Figure 1.**
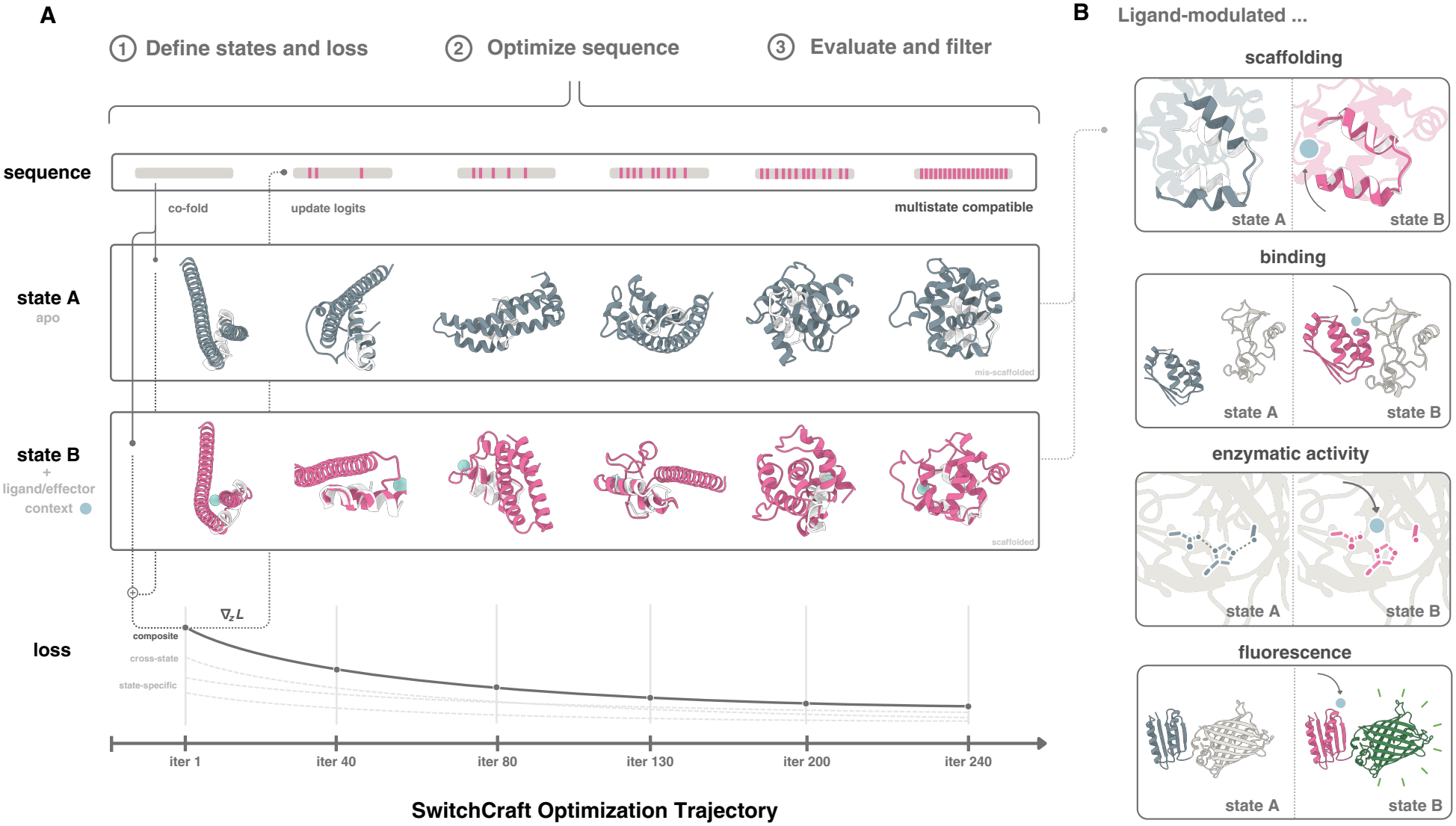
Overview of the SwitchCraft design protocol. **(A) 1** User specifies molecular states and loss functions defining the desired modulation of protein function. **2** SwitchCraft iteratively optimizes a shared sequence to be compatible with multiple states. At each iteration, the sequence is co-folded in each state’s molecular context, the corresponding losses are evaluated and combined, and gradients of the total loss (∇_**z**_L) are back-propagated to update the sequence in logits space. Following optimization, a single tied LigandMPNN redesign step is performed across the predicted state structures. **3** Candidate sequences are evaluated and filtered using task-specific structural and functional criteria. **(B)** Examples of ligand-modulated motif scaffolding, target binding, enzymatic activity, and fluorescence explored in this work.

In principle, SwitchCraft can be applied to design any protein functions and modulatory behaviors that can be described via a mathematical loss over structure predictions. Here, we focus on functions described via binding interfaces or scaffolding residue motifs, as these have well-understood corresponding loss functions. In particular, binding functions are promoted via inter-chain structural confidence metrics while functional motifs are promoted via an approximation of motif RMSD. Additional losses, such as protein language model or sequence similarity losses, can be applied to directly the shared sequence representation, for example when engineering a natural protein within a functional family. Our protocol can be applied for any effector molecule without modification across ligand classes (i.e., small molecule, ion, or macromolecular effectors). Throughout, we co-fold with Boltz-1 (Wohlwend et al., 2025), although the algorithm is compatible with any AlphaFold3-family model.

We first assess SwitchCraft’s ability to design ligand-modulated function through an *in silico* motif-scaffolding benchmark, an approach widely used to evaluate functional protein design by assessing the recovery of target motif geometries (Watson et al., 2023; Wang et al., 2022). We select 24 motifs from the RFdiffusion benchmark (Watson et al., 2023) and introduce two ligand-dependent motif-scaffolding tasks: *positive allostery*, where ligand binding is necessary to support the motif, and *negative allostery*, where ligand binding disrupts the motif. We select five effectors representing different molecular classes: Mg^2+^, Zn^2+^, flavin adenine dinucleotide (FAD), the small-molecule ligand OQO, and double-stranded DNA (dsDNA; sequence GAATTC). For each motif–effector–allostery combination, we generate candidate sequences with SwitchCraft and evaluate whether the predicted structures preserve the target motif in the desired state while disrupting it in the opposing state (Methods, Section A2). Out of 240 settings, we obtain at least one successful design in 69 settings across 11 motifs, with successes spanning all five effectors. Successful designs exhibit diverse predicted conformational changes, ranging from local rearrangements to global fold switching, with apo–holo RMSDs of 5.2–15.8 Å among the representative examples (Fig. S1; Fig. S2). Success rates varied across motifs and allosteric directions, with some combinations yielding no successful designs at the evaluated sampling budget.

### *De novo* design of zinc-modulated PD-L1 binders

Advances in computational protein design have made it increasingly feasible to generate high-affinity minibinders to user-specified targets, but these methods produce constitutive binders intended to engage their targets agnostic to molecular context (Watson et al., 2023; Pacesa et al., 2025; Cho et al., 2025). Extending this capability to interactions that depend on ligands or other molecular species would enable a richer class of protein functions. Such control is particularly valuable in therapeutic development, where selective target engagement is imperative. Masked antibodies address this challenge by physically occluding the antigen binding site until tumor associated proteases cleave the mask and restore binding (Trang et al., 2019; Donaldson et al., 2009). Rather than relying on proteolytic activation, target recognition could instead be made directly responsive to physicochemical differences such as pH or ion concentration gradients. Recycling antibodies, for example, have been designed to exploit pH or Ca^2+^ concentration gradients between plasma and endosomes, allowing antigen binding and release to vary across compartments (Hironiwa et al., 2016).

We sought to test whether SwitchCraft could design for such modulated binding behavior, without starting from an existing binder sequence. We selected Zn^2+^ as the effector and PD-L1 as the target, an important immune checkpoint whose blockade has become a major strategy in cancer therapy (Brahmer et al., 2012; Ribas and Wolchok, 2018). SwitchCraft was provided with two design states: a zinc free state in which binding between the design and PD-L1 was penalized; and a zinc bound state in which binding interactions to both PD-L1 and Zn^2+^ were promoted (see Methods A3). With this specification, we generated approximately 10,000 SwitchCraft designs and filtered them using predicted target ipTM, pLDDT, binder compactness, and self-consistency RMSD, yielding 13 designs for experimental characterization (Fig. S4). Binding to PD-L1 was measured by biolayer interferometry (BLI) across buffers containing 0 to 200 *µ*M Zn^2+^ concentration (Methods, Section A3.2).

Of the 13 designs tested, two designs presented the desired zinc-induced binding behavior. Designs 2874 and 278 exhibited no detectable binding to PD-L1 in the absence of zinc, but acquired measurable binding upon sufficient addition of Zn^2+^ (Fig. 2C,G). Neither showed significant sequence similarity to proteins in NCBI nr, with the strongest alignments sharing 38.9% and 32.3% sequence identity, respectively. For design 2874 (Fig. 2A), binding was detected at 15 *µ*M Zn^2+^ and a resolved affinity (*K*_*D*_ = 1.9 *µ*M) was measured at 20 *µ*M Zn^2+^. Design 278 (Fig. 2E) similarly showed detectable binding only at 20 *µ*M Zn^2+^ and reached a measured affinity of *K*_*D*_ = 746 nM at 50 *µ*M Zn^2+^. The predicted complexes suggest that Zn^2+^ participates directly in formation of the designed protein–protein interfaces. In design 2874, the zinc ion is coordinated by three histidines and one aspartate, with one histidine contributed by PD-L1 and the remaining residues contributed by the binder (Fig. 2B). In design 278, Zn^2+^ is similarly coordinated by two histidines from the binder and one from PD-L1 (Fig. 2F). In both cases, the predicted zinc coordination shell spans the protein–protein interface, providing a plausible mechanism for stabilization of the heterodimeric complex. The predicted model, in concordance with the zinc-dependent BLI response, point toward a genuine metal-mediated functional change.

**Figure 2.**
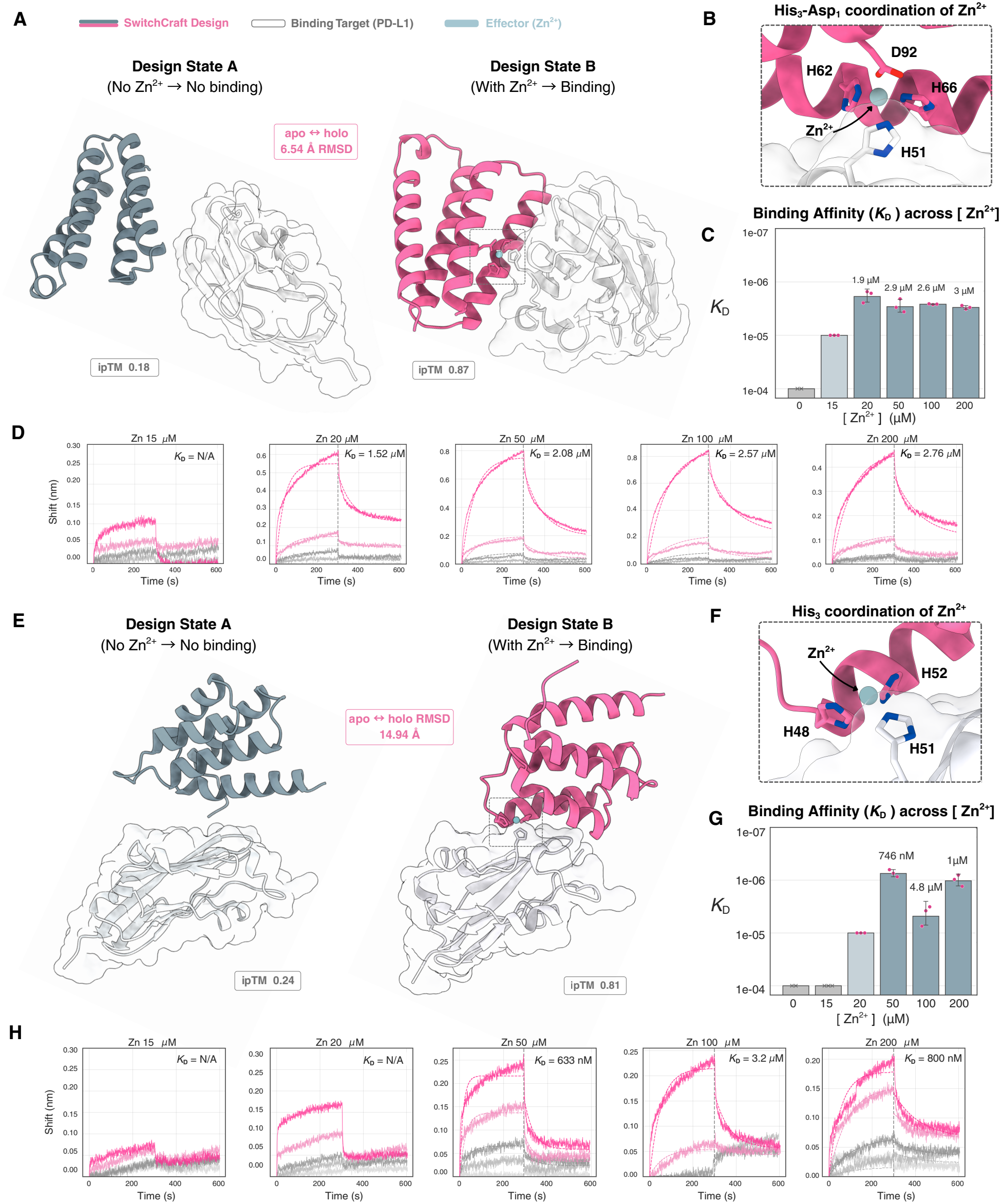
De novo design of zinc-induced PD-L1 binders. **A**,**E** Predicted zinc-free structures of designs 2874 and 278 (blue) and zinc-bound complexes (pink), respectively. Both designs exhibit increased predicted binding confidence in the presence of Zn^2+^, with corresponding ipTM and crossRMSD values shown. **B**,**F** Predicted Zn^2+^ coordination at the binding interfaces, involving histidine and aspartate residues contributed by the binder and PD-L1. **C**,**G** Binding affinities (*K*_*D*_) determined from BLI measurements across Zn^2+^ concentrations. **D**,**H** Corresponding BLI sensorgrams showing association and dissociation kinetics at each Zn^2+^ concentration.

### Engineering a modulatory switch into T4 lysozyme

Enzymatic regulation is ubiquitous in biology allowing catalytic activity to adapt continuously to changes in cellular state through interactions with small molecules, metabolites, and ions. Ca^2+^ among many others is a prevalent secondary messenger, regulating diverse enzymes including calpains whose proteolytic activity is activated by calcium-dependent reorganization of the active site, and mitochondrial dehydrogenases which couple cellular energy demand to ATP production (Hosfield et al., 1999; Hoeflich and Ikura, 2002; Denton, 2009). We wondered whether SwitchCraft could engineer such ligand-dependent control into existing enzymes.

We selected bacteriophage T4 lysozyme as a testbed, given its extensively characterized structure, catalytic mechanism, and mutational landscape (Matthews and Remington, 1974; Matthews, 1996), and chose Ca^2+^ as the regulatory effector. Unlike the *de novo* binder designs, optimization was initialized from the wild-type T4 lysozyme sequence and constrained to remain similar to it in order to preserve enzymatic function. We specified two molecular states with corresponding loss functions to preserve catalytic activity in the calcium-free state and disrupt the active site upon Ca^2+^ binding (Methods, Section A4). From 1,000 generated sequences, we selected 11 designs based on preservation of the active site in the calcium-free state, disruption of the active site in the calcium-bound state, predicted Ca^2+^ binding confidence, and the absence of individual substitutions previously reported to be deleterious (Rennell et al., 1991) (Fig. 3D). The selected sequences remained highly conserved relative to the parental protein, with most introduced mutations concentrated near the catalytic cleft at residues 20–30. Design 860 achieved a predicted calcium-binding ipTM of 0.83, whereas the parental T4 lysozyme had a median ipTM of 0.47 and no prediction above 0.67 across independent predictions (Fig. 3E).

**Figure 3.**
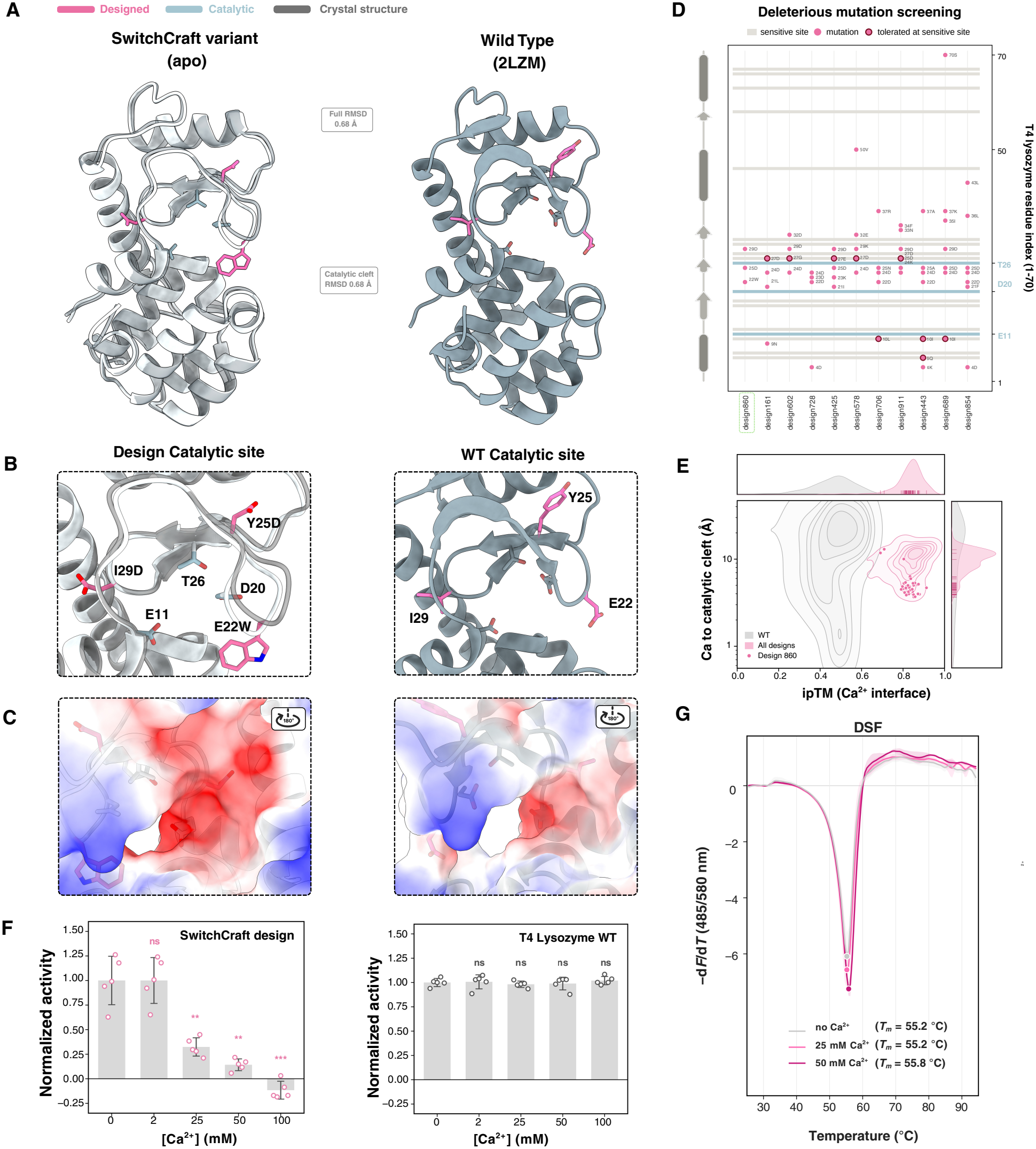
Engineering a modulatory switch into natural enzymes. **A** Predicted apo structure of design 860 (white), overlaid with the crystal structure of design 860 lacking Y25D (gray), compared with WT T4 lysozyme (PDB 2LZM). Designed and catalytic residues are highlighted in pink and teal, respectively. **B** Comparison of the designed and WT catalytic sites, highlighting substitutions E22W, Y25D, and I29D. The model positions bulky Trp22 at the entrance to the active-site tunnel, potentially constricting the opening. **C** Electrostatic surface representations show mutations Y25D and I29D enhancing the negatively charged environment surrounding catalytic residues Glu11 and Asp20, suggesting a plausible mechanism for Ca^2+^ binding. **D** Mutations relative to WT T4 lysozyme across the 11 experimentally tested SwitchCraft designs, compared with known deleterious single-point mutations. **E** Predicted Ca^2+^ binding confidence (ipTM) versus distance to the catalytic cleft for WT and SwitchCraft designs, highlighting design 860. **F** Normalized enzymatic activity across Ca^2+^ concentrations, demonstrating calcium-dependent inhibition of design 860 while WT lysozyme remains unaffected. **G** Differential scanning fluorimetry of design 860 demonstrating unchanged melting temperatures across Ca^2+^ concentrations.

To evaluate the 11 candidates experimentally, we used a high-throughput cell-free expression system that enabled parallel assessment of protein production and in vitro lysozyme activity. All 11 candidates were expressed, as assessed by SDS–PAGE (Fig. S5). Of these, design 860 showed a calcium-dependent change in the fluorescence based lysozyme assay consistent with suppression of enzymatic activity. Design 860 retained the catalytic residues Glu11 and Asp20 and the active-site residue Thr26, while introducing three proximal substitutions: E22W, Y25D, and I29D (Fig. 3B).

To further characterize the calcium-dependent response observed in the initial screen, we purified design 860 and measured its enzymatic activity, albeit requiring a higher enzyme concentration than WT for quantification, across a range of Ca^2+^ concentrations. Activity decreased from approximately 100% at 2 mM Ca^2+^ to 33% at 25 mM Ca^2+^ and reached background levels at 100 mM Ca^2+^ (Fig. 3F, Fig. S6). In contrast, the parental T4 lysozyme showed no detectable change in activity across the same calcium range, demonstrating that calcium sensitivity was conferred by the designed substitutions rather than representing an intrinsic response of the parental enzyme (Fig. 3F). To determine whether the loss of activity resulted from calcium-induced destabilization, we measured the thermal stability of design 860 by differential scanning fluorimetry across the same calcium range. Its melting temperature remained unchanged under all conditions tested (Fig. 3G), arguing against gross calcium-induced destabilization as the cause of activity loss.

The predicted calcium-free structure of design 860 preserves the native T4 lysozyme fold and active-site geometry (0.97 Å across catalytic residues). A closely related variant lacking the Y25D substitution was crystallized in the apo state and closely matched this predicted conformation, providing experimental support for the designed active state (Fig. 3B). Structural modeling of design 860 predicted a calcium-associated state in which mutations Y25D and I29D enhance the negatively charged environment surrounding the native catalytic residues Glu11 and Asp20 (Fig. 3C). The model positioned Trp22 at the entrance to the active-site tunnel, where its bulky side chain constricts the opening, suggesting that local steric and electrostatic effects could couple Ca^2+^ exposure to impaired catalysis. Taken together, these results demonstrate that SwitchCraft identified a productive combination of active-site substitutions that converted an otherwise calcium-insensitive enzyme into a calcium-responsive variant.

### Design of conditionally fluorescent proteins

Dynamic readouts that translate chemical binding events into fluorescent signals offer powerful tools for probing cellular metabolism and signaling (Miyawaki et al., 1997; Zhang et al., 2002; Frommer et al., 2009; Frei et al., 2024). While engineering ligand-dependent structural transitions into fluorescent proteins has enabled real-time visualization of small inorganic ions, adapting these mechanisms to larger, structurally complex cofactors remains a significant bottleneck. A major limitation of conventional approaches is their reliance on naturally occurring ligand-binding domains that undergo conformational changes upon ligand recognition (Marvin et al., 2011, 2013; Lobas et al., 2019). When targeting bulky cofactors without well characterized native protein binding partners, *de novo* design becomes necessary to create tailored binding pockets from scratch. We hypothesized that SwitchCraft could overcome these distinct structural barriers, particularly bypass the need for natural binding domain scaffolds, engineering versatile, ligand-inducible conformational changes that couple the recognition of common organic analytes directly to dynamic fluorescent responses.

To establish a generalizable protocol for these engineered switches, we adopted the circularly permuted green fluorescent protein (cpGFP) reporter system. In cpGFP-based sensors, ligand binding triggers a structural rearrangement within an integrated switch domain that alters the chemical microenvironment around the cpGFP chromophore, driving a measurable change in fluorescence intensity (Fig. 4A) (Nakai et al., 2001; Marvin et al., 2013). Notably, to the best of our knowledge, all cpGFP reporters reported to date rely on a preexisting native protein that binds the analyte of interest. To test whether SwitchCraft could generate fully *de novo* switches capable of modulating cpGFP, we selected two bioenergetically central cofactors as design targets: S-adenosylmethionine (SAM) and adenosine triphosphate (ATP). SAM, the primary methyl donor in epigenetic and metabolic pathways, presents a sterically bulky, zwitterionic architecture featuring a positively charged sulfonium center flanked by flexible adenine and amino acid moieties. ATP, the universal cellular energy currency and an essential allosteric regulator, presents an even steeper engineering hurdle; at physiological pH, its polyphosphate tail carries a high negative charge density, requiring precise coordination networks to overcome severe electrostatic repulsion while stabilizing its bulky adenine core.

**Figure 4.**
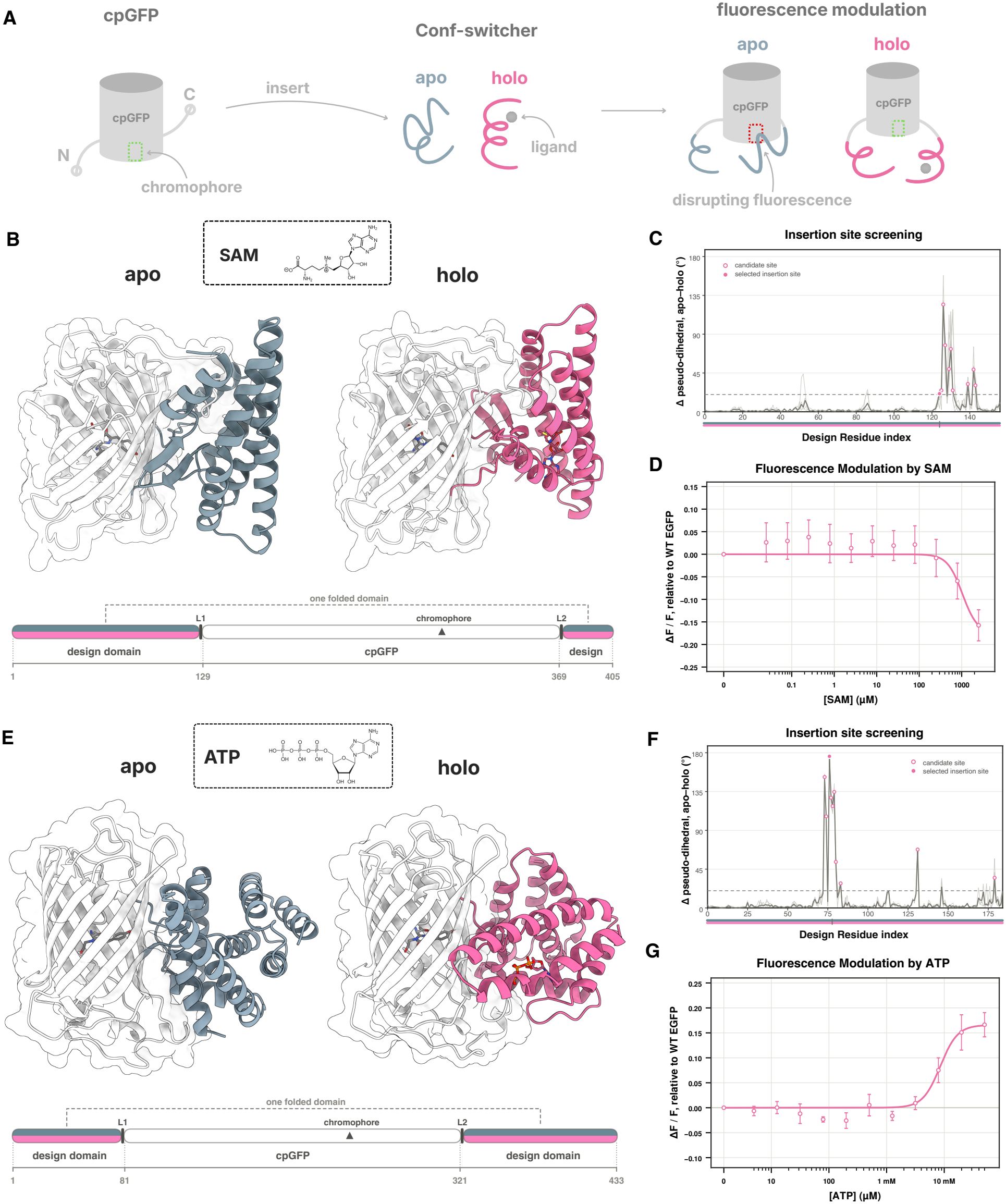
Design of conditionally fluorescent proteins. **A** Schematic of the design strategy. An EGFP-derived circularly permuted GFP (cpGFP) is inserted into a SwitchCraft-designed conformational switch, coupling ligand-induced structural changes to fluorescence modulation. **B**,**E** Predicted apo and holo structures of the SAM- and ATP-responsive designs, respectively, with the conformational switch in blue (apo) and pink (holo) and cpGFP in gray. Linear schematics indicate the insertion sites, linkers (L1 and L2), and chromophore positions. **C**,**F** cpGFP insertion-site selection based on predicted backbone pseudo-dihedral angle changes between apo and holo states, highlighting candidate and selected positions. **D**,**G** Fluorescence responses (Δ*F/F*) relative to WT EGFP across SAM and ATP concentrations, respectively, exhibiting ligand-dependent decreases and increases in fluorescence.

We first used SwitchCraft to design ligand-responsive conformational switches independently of the fluorescent reporter, specifying apo and holo states with objectives that promoted ligand binding and substantial conformational changes between states (Methods, Section A5). Across SAM and ATP, SwitchCraft generated 13,858 candidate sequences, of which 54 passed structural quality filters (Fig. S7A–D). We subsequently inserted an EGFP-derived cpGFP reporter into these designs at positions exhibiting large predicted backbone dihedral angle Fig. S7E). Since cpGFP was not modeled at the time of generating the conformational switcher, we then inspected the refolded structures of the designs passing filter with the cpGFP inserted and excluded any structures where a notable steric clash happens incorporating the cpGFP. Ultimately, we finalized on three ATP and seven SAM designs to proceed with wet lab validation and characterization (Fig. S8).

To identify designs exhibiting ligand-dependent fluorescence modulation, we initially screened the fusion constructs at high analyte concentrations, using wild-type EGFP as a control for fluorescence changes unrelated to the designed conformational switch (Methods, Section A5). Two of the three ATP designs and one of the seven SAM designs exhibited fluorescence changes exceeding those observed for WT EGFP (Fig. S9). Notably, both ATP design hits were derived from the same conformational switch, differing only in their cpGFP insertion sites (Fig. S8A).

We purified the ATP design with the largest absolute fluorescence change relative to baseline and the successful SAM design, then characterized their responses across titrations of the corresponding ligands (Methods, Section A5). The predicted apo and holo structures of the selected SAM and ATP designs are illustrated in Fig. 4B,E, respectively. Both designs exhibited ligand-dependent fluorescence modulation, with the SAM design showing a decrease in fluorescence (Δ*F/F* ≈ −0.16) and the ATP design showing an increase (Δ*F/F* ≈ 0.17) at the highest analyte concentration (Fig. 4D,G). Notably, the observed fractional fluorescence changes were comparable to those reported for initial, unoptimized cpGFP sensor constructs with Δ*F/F* approximately 0.1–0.2 (Marvin et al., 2011, 2013; Hario et al., 2024). To assess ligand selectivity, we tested the successful ATP design against the structurally related nucleotides adenosine diphosphate (ADP) and adenosine monophosphate (AMP). The design exhibited a stronger fluorescence response to ATP than to ADP or AMP at intermediate concentrations, with ATP showing a consistent response across replicates. In contrast, ADP elicited an appreciable response only at the highest concentration tested (50 mM), where substantial variability was observed across replicates (Fig. S10). Together, these results demonstrate that *de novo* designed conformational switches can produce fluorescence responses comparable to initial constructs in established biosensor engineering pipelines, providing a foundation for further optimization without relying on naturally occurring ligand-responsive scaffolds.

## Discussion

We introduce SwitchCraft, a general framework for designing ligand-modulated protein functions by jointly optimizing a shared, generated sequence across multiple molecular states. We demonstrate its ability to design ligand-dependent function through computational motif scaffolding and experimental validation across three settings: protein binding, enzymatic activity, and fluorescence. Remarkably, even with testing fewer than 15 candidate designs in each setting, we achieved the *de novo* design of zinc-dependent protein binders, the introduction of calcium-dependent regulation into an existing enzyme, and the *de novo* design of conformational switches to construct ligand-responsive fluorescent proteins. Together, these results demonstrate the ability to design conditional protein functions directly from structural and functional specifications, without requiring a predefined mechanism.

An important implication of SwitchCraft is the possibility of designing increasingly complex protein functions without having to prescribe their underlying molecular mechanisms. The user simply specifies the desired behavior across molecular states and defines loss functions that encourage the corresponding outcomes. This flexibility is reflected in our experimental results, where distinct forms of ligand modulation, from metal coordination at a protein-binding interface to designed ligand-responsive conformational switches, arise from the same general framework. More broadly, SwitchCraft provides a versatile approach to protein design in which new functions and modulatory behaviors can be explored as long as their desired molecular states can be specified and appropriate loss functions formulated.

An important direction for future work is extending SwitchCraft beyond the prediction of individual molecular states to explicitly model the conformational pathways, kinetics, and energetics of transitions between them. Our current approach relies on co-folding models to predict ligand-dependent structural differences, which may not always reflect the true conformations or mechanisms observed experimentally. Importantly, however, SwitchCraft is agnostic to the underlying co-folding model, allowing improvements in structure prediction to be readily incorporated into the design process. As models capable of capturing protein dynamics and transition energetics continue to develop (Jing et al., 2024; Gastegger et al., 2026; Tang et al., 2026), they could similarly be integrated into the framework, providing a path toward the design of more complex protein functions.

To envision such complex functions, we might first look to the remarkable molecular machinery that nature enjoys. ATP synthase harnesses a proton gradient to drive rotary motion and synthesize ATP (Boyer, 1997), kinesin walks along microtubules through coordinated cycles of nucleotide binding and hydrolysis (Yildiz et al., 2004), and the ribosome orchestrates successive molecular movements to translate genetic information (Frank and Agrawal, 2000). While we have yet to design constructs that rival such complexity, the way these machines operate suggests a path forward. Their functions can be understood as a series of molecular states and the transitions that connect them. It is the coordination of these individual changes, rather than any single structure, that gives rise to their complex behavior.

Akin to how complex computations can be described through state machines, molecular functions might similarly be understood and designed through networks of simpler state transitions. One could imagine specifying a desired protein function as a state-transition diagram, describing the requirements of each state and the events connecting them. For example, a protein might recognize a target upon binding one metabolite, activate a catalytic site in response to another, and release its product to reset. This would shift protein design from specifying individual structures to programming sequences of conditional behaviors. SwitchCraft offers a starting point for this vision by enabling the design of individual ligand-controlled switches from user-specified molecular states. The next challenge is to compose these switches into larger systems, where individual molecular events are coordinated through the appropriate kinetics, energetics, and directionality. We hope that SwitchCraft can provide a foundation for this progression, from the design of individual molecular switches to increasingly complex and controllable protein functions.

## Acknowledgements

This work was supported by the National Institute of General Medical Sciences of the National Institutes of Health under award 1R35GM141861 (to B.B.), the NSF AI Institute for Foundations of Machine Learning (IFML), and the UT-Austin Center for Generative AI. M.B. was supported by the NSF Graduate Research Fellowship Program. B.J. was supported by a Department of Energy Computational Science Graduate Fellowship under Award Number DE-SC0022158. M.B. was supported by the MIT-IBM Schwarzman College of Computing Fellowship.

## Code Availability

Code implementing SwitchCraft is available at https://github.com/bjing2016/switchcraft.

## Methods

### A1 SwitchCraft design protocol

SwitchCraft optimizes a common amino acid sequence under structural constraints defined across multiple molecular states. Each state specifies a molecular context for Boltz-1 (Wohlwend et al., 2025), and the design specification identifies mutable residues and the loss functions to be optimized. Amino acid identities are parameterized by logits **z** ∈ ℝ^20×*L*^ for a protein of length *L*. At each iteration, the same sequence representation is co-folded separately in every state. Losses computed from these predictions are combined into a scalar objective,

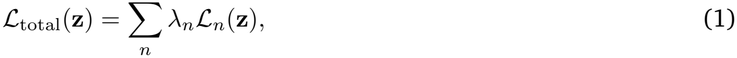

where *λ*_*n*_ is the weight assigned to loss *n*. Gradients of this objective update the shared sequence logits. Optimization uses 240 steps with a four-stage schedule adapted from BoltzDesign-1 (Cho et al., 2025; Pacesa et al., 2025), progressing from a continuous representation to discrete amino acid identities. Specified residues can be held fixed during optimization.

The principal structural losses use Boltz-1’s predicted residue-pair distance distributions (distograms). Let 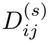 be the distance distribution for positions *i* and *j* in state *s*, with bin probabilities 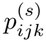 and bin midpoints *d*_*k*_.

#### MotifLoss and AntiMotifLoss

For a target motif *M* with reference residue positions **r**^∗^, MotifLoss minimizes the expected squared error in pairwise motif distances:

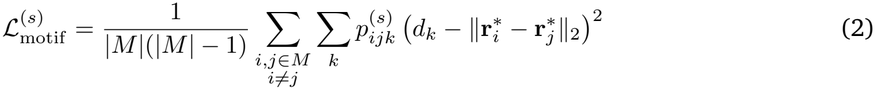

Reference positions are C*β* atoms, or C*α* for glycine. AntiMotifLoss discourages the same geometry, with *ℒ*_anti-motif_ = −0.5*ℒ*_motif_.

#### BindingLoss and AntiBindingLoss

BindingLoss scores confident contacts between the designed protein and a specified molecular component. For a distance cutoff *a*, define

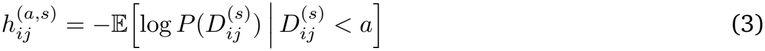

For each ligand token *j*, we sum its two lowest 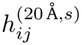 values over protein positions, yielding *b*_*j*_. If *b*_(q)_ denotes the *q*th smallest value over ligand tokens, then

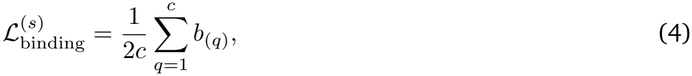

AntiBindingLoss disfavors these contacts and is defined as *ℒ*_anti-binding_ = −0.5*ℒ*_binding_.

#### ContactLoss

Ths is applied to every state and favors confident intraprotein interactions between residues separated by at least nine sequence positions:

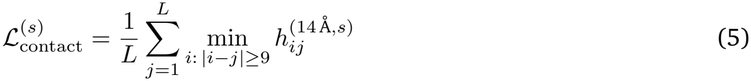

#### ConfChangeLoss

A cross-state loss favors differences in intraprotein distance distributions:

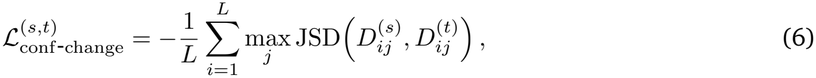

where JSD is the Jensen–Shannon divergence.

#### Additional constraints

- **SequenceSimilarityLoss** encourages retention of a reference sequence by maximizing the mean probability assigned to its amino acids:

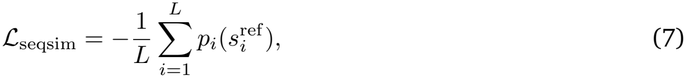

where *p*_*i*_(*a*) is the optimized amino acid probability at position *i*, 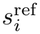 is the reference residue, and *L* is the sequence length.
- **LanguageModelLoss** encourages consistency with the sequence preferences of a pretrained protein language model by minimizing the cross-entropy between the optimized residue distributions and the model’s predictions:

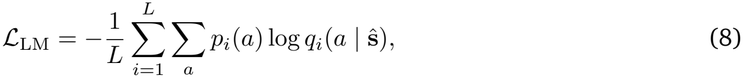

where ŝ is the discrete sequence obtained by taking the most probable residue at each position, and *q*_*i*_(*a* | ŝ) is the probability assigned to residue *a* by the language model. The language model is held fixed during optimization, with gradients propagated only through the optimized amino acid distributions.
- **RadiusOfGyrationLoss**. Following BoltzDesign, we optionally penalize overly extended conformations using a radius-of-gyration loss. We adapt this loss to operate directly on predicted distance distributions, estimating the radius of gyration as:

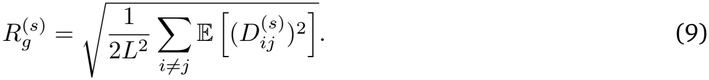

A penalty is applied when the estimated radius exceeds a sequence-length-dependent threshold.
- **Custom losses**. Users can also define new differentiable losses acting on individual states, across states, or directly on the shared sequence. In principle, any desired functional behavior that can be expressed as a differentiable objective can be incorporated into SwitchCraft.

Following BindCraft and BoltzDesign (Pacesa et al., 2025; Cho et al., 2025), we perform an additional sequence redesign step to mitigate overoptimization against the cofolding model. We use LigandMPNN (Dauparas et al., 2025), tying residue logits across states to generate a shared sequence compatible with all desired conformations (Dauparas et al., 2022; Praetorius et al., 2023). All subsequent structural evaluations and filtering are performed on the redesigned sequences.

#### A1.1 Computational evaluation and filtering

After sequence optimization, candidate designs are independently co-folded in the specified molecular states. For the computational benchmarks, five structures are predicted per state. Motif RMSD measures agreement with a prescribed structural motif, intraRMSD is the mean pairwise RMSD between samples of the same state, and crossRMSD is the mean RMSD between samples of different states. Designs are also assessed using pLDDT, ipTM when binding is specified, and geometric properties such as radius of gyration. Application-specific selection thresholds are reported below.

### A2 In silico motif-scaffolding benchmark

We evaluated SwitchCraft on a multistate motif-scaffolding benchmark using 24 structural motifs from the RFdiffusion benchmark (Watson et al., 2023). For each motif, we designed protein scaffolds under two objectives: positive allostery, in which the target motif is preserved in the effector-bound (holo) state and disrupted in the effector-free (apo) state; and negative allostery, in which the motif is preserved in the apo state and disrupted in the holo state.

We considered five effectors spanning distinct molecular classes: Mg^2+^, Zn^2+^, flavin adenine dinucleotide (FAD), the small-molecule ligand OQO, and double-stranded DNA (dsDNA; sequence `GAATTC`). For each of the 240 motif–effector–allostery combinations, we generated 100 candidate sequences using the standard SwitchCraft optimization and multistate sequence-redesign procedure (Section A1).

Designs were evaluated by predicting both apo and holo structures and measuring the RMSD of the scaffolded motif relative to its target geometry. A design was considered successful if it satisfied:

- Desired-state motif RMSD *<* 1.0 Å
- Opposing-state motif RMSD *>* 1.0 Å
- Motif RMSD difference between states ≥ 0.5 Å
- Low within-state structural variation

Success counts were aggregated across 100 generated sequences per motif–effector–allostery combination. Success varied across motifs, effectors, and allosteric directions, with some combinations yielding successful designs for positive allostery but not negative allostery, or vice versa. Representative predicted structures and complete success-count heatmaps are provided for positive (Fig. S1) and negative (Fig. S2) allostery.

### A3 Zinc-modulated PD-L1 binder design

#### A3.1 Design specification and filtering

SwitchCraft optimized a shared sequence across two design states: zinc-free and zinc-bound. In the zinc-free state, we applied `AntiBindingLoss`(`design`, PD-L1) to disfavor formation of the design–target complex. In the zinc-bound state, we applied `BindingLoss`(`design`, `PD-L1`) and `BindingLoss`(`design`, Zn^2+^) to promote binding to the target and effector, respectively. The same sequence was optimized jointly across both states using the standard SwitchCraft optimization procedure (Section A1). Approximately 10,000 candidate sequences were generated before filtering.

Generated designs were filtered to have a predicted target ipTM below 0.5 in the zinc-free state and above 0.8 in the zinc-bound state, pLDDT of at least 0.8 in both states, and binder radii of gyration below 16 Å in both states. Designs were additionally required to have a self-consistency RMSD of at most 2 Å between the designed and redesigned zinc-bound structures (Fig. S3). After filtering, 13 designs were selected for experimental characterization (Fig. S4). None showed a strong full-length match to a known protein in NCBI nr using BLASTP; the strongest alignment across the set had *E* = 0.044 and 32.3% sequence identity over 65 residues.

#### A3.2 Cell-free expression and biolayer interferometry

Designed binders were produced using Adaptyv Bio’s cell-free protein expression platform. Binding to PD-L1 was characterized by biolayer interferometry (BLI) in triplicate. Measurements were performed at Zn^2+^ concentrations of 0, 15, 20, 50, 100, and 200 *µ*M, with ZnCl_2_ used as the zinc source. Analyte concentrations of 0, 31.6, 100, 316.2, and 1000 nM were used, with 0 nM serving as a reference. The assay buffer contained 10 mM HEPES, 150 mM NaCl, and 0.2% Tween-20 at approximately pH 7.

Binding affinities (*K*_*D*_) were estimated using a 1:1 Langmuir binding model where the observed response permitted reliable fitting; conditions showing detectable binding for which an affinity could not be resolved were reported as detected but not resolved.

### A4 Calcium-modulated T4 lysozyme

#### A4.1 Design specification and filtering

To introduce calcium-dependent regulation into T4 lysozyme, we initialized SwitchCraft from the wild-type sequence and specified two states corresponding to an active calcium-free enzyme and an inactive calcium-bound enzyme. In the calcium-free state, `MotifLoss` was used to preserve the native geometry of the catalytic residues, maintaining an active-site configuration compatible with enzymatic activity. Conversely, in the calcium-bound state, `AntiMotifLoss` encouraged disruption of this catalytic geometry, while `LigandContactLoss` promoted interactions between Ca^2+^ and residues surrounding the active site. We additionally applied `SeqSimLoss` to limit divergence from wild-type T4 lysozyme, preserving the native sequence where possible, and `LMLoss` to penalize sequences with low likelihood under a pretrained protein language model, encouraging substitutions consistent with learned protein sequence statistics. The shared sequence was optimized across both states following the standard SwitchCraft protocol (Section A1).

We screened the first 1,000 generated designs using four criteria: (1) `MotifLoss` *<* 10 to ensure preservation of the catalytic geometry in the calcium-free state; (2) `AntiMotifLoss` *<* −0.5 × `MotifLoss` to require sufficient disruption of the catalytic geometry in the calcium-bound state; (3) Ca^2+^-interface ipTM *>* 0.75 in the calcium-bound state; and (4) no substitutions matching a conservatively expanded set of deleterious mutations derived from the experimental mutational analysis of T4 lysozyme by Rennell et al. (1991). Loss values were taken from the final optimization iteration. Candidates passing these filters were ranked by the total number of substitutions relative to wild-type T4 lysozyme, prioritizing designs with minimal sequence divergence. 11 candidates were ultimately selected for experimental testing.

In retrospect, the proposed mechanism of design 860 suggests that the predicted distance between Ca^2+^ and the catalytic cleft could have served as an additional filtering criterion (Fig. 3E). However, we did not constrain this distance during selection, as we hypothesized that distal Ca^2+^ binding sites could also induce allosteric regulation of catalytic activity, although none of the experimentally tested designs demonstrated such a mechanism.

#### A4.2 High-throughput cell-free expression screening

Cell-free protein expression was performed using the PUREfrex® 2.0 mini reconstituted transcription–translation system (GeneFrontier), which is based on the PURE (Protein synthesis Using Recombinant Elements) system composed of purified *E. coli* ribosomes, translation factors, amino acids, and T7 RNA polymerase. Template DNAs encoding 11 candidate constructs were designed to contain a T7 promoter, Shine–Dalgarno sequence, open reading frame, and stop codon. Linear DNA templates were used for expression screening and were purchased from Twist Bioscience.

Protein synthesis reactions were assembled on ice in a total volume of 50 *µ*L per construct, containing Solution I (amino acids, NTPs, tRNAs, and substrates), Solution II (translation and transcription factors), Solution III (ribosomes), template DNA, and nuclease-free water, following the manufacturer’s recommendations. Template DNA was added at a final concentration corresponding to approximately 2 nM DNA molecules. Reactions were incubated at 37 °C for 6 h in a heat block. Negative controls lacking template DNA and a positive control (DHFR) supplied with the kit were included in each experiment.

Following incubation, reactions were diluted with an equal volume of water prior to addition of 3× SDS–PAGE sample buffer to prevent salt-induced precipitation. Samples were heated at 95 °C for 5 min, and an equivalent of 1 *µ*L reaction volume was loaded per lane onto 10–20% gradient SDS–PAGE gels. Gels were stained to visualize total protein, and expression of the target proteins was assessed based on the presence of bands at the expected molecular weight (approximately 18.7 kDa).

#### A4.3 Cloning, protein expression, and purification of design 860

The DNA sequence encoding design 860 was codon-optimized for high-level expression in *Escherichia coli*, chemically synthesized, and cloned into the pET-28a expression vector. This construct introduces an N-terminal His_6_–SUMO fusion tag to facilitate soluble expression and affinity purification. The codon-optimized gene sequence is provided below.

##### Design 860 codon-optimized DNA sequence

~~~
1   ATGAATATTTTTGAAATGTTACGTATTGATGAAGGACTGCGCCTGAAAATCTATAAAGAC 60
61  ACCTGGGGTTACGATACAATCGGCGACGGTCACCTGTTGACTAAGAGTCCGAGCCTGAAT 120
121 GCGGCTAAATCTGAATTAGATAAAGCAATTGGGCGTAACACGAACGGCGTTATCACCAAA 180
181 GACGAAGCTGAGAAGCTGTTCAACCAGGATGTGGACGCCGCGGTACGGGGTATCCTCAGA 240
241 AATGCAAAACTGAAACCGGTTTACGATTCCCTTGACGCTGTCCGTCGCGCGGCTCTGATT 300
301 AACATGGTTTTCCAGATGGGCGAAACTGGTGTGGCAGGCTTTACCAACAGCCTGCGTATG 360
361 CTGCAACAGAAACGCTGGGATGAAGCCGCTGTAAACCTGGCGAAGTCTCGTTGGTATAAT 420
421 CAGACTCCGAACCGTGCAAAACGCGTTATCACGACCTTCCGTACTGGTACCTGGGACGCT 480
481 TACAAAAACCTG 492
~~~

The expression plasmid (design 860) was transformed into *E. coli* BL21 (DE3) cells (New England Biolabs, MA). A single colony was picked and incubated with 100 mL Terrific Broth (TB) containing 50 *µ*g/mL kanamycin at 37 °C. After the optical density at 600 nm (OD_600_) reached approximately 0.6, isopropyl *β*-D-1-thiogalactopyranoside (IPTG) was added to the culture to a final concentration of 0.5 mM. The cells were incubated for another 16 h at 18 °C and then harvested by centrifugation (6,000 ×*g* for 25 min at 4 °C). The cell pellets were collected and stored at −80 °C.

Cell pellets were suspended in lysis buffer (20 mM Tris, 20 mM imidazole, 150 mM NaCl, pH 7.5). After sonication and centrifugation (22,000 ×*g* for 25 min at 4 °C), the supernatant was loaded onto a nickel–nitrilotriacetic acid (Ni–NTA) agarose column equilibrated with lysis buffer (20 mM Tris, 20 mM imidazole, 150 mM NaCl, pH 7.5). The column was washed using the lysis buffer (approximately 7 column volumes). The target proteins were then eluted with elution buffer (20 mM Tris, 250 mM imidazole, 150 mM NaCl, pH 7.5; approximately 5 column volumes).

The pooled protein fractions were concentrated using a protein concentrator (10K Pall®) and injected onto HiLoad 16/600 Superdex 75 prep grade columns (Cytiva) using a Bio-Rad chromatography system. Elution was carried out at a flow rate of 0.8 mL/min with a running buffer comprising 20 mM Tris-HCl (pH 7.5) and 150 mM NaCl at 4 °C. UV absorbance at 280 nm was monitored with a Bio-Rad detector to track the elution profiles. Molecular weights were calculated based on the calibration curve for elution volumes versus the logarithm of the molecular weight of Gel Filtration Standard (Bio-Rad). Following size-exclusion chromatography, protein was concentrated to 10 mg/mL for the subsequent lysozyme activity assay.

#### A4.4 Lysozyme activity assay

Lysozyme activity was measured using the EnzChek™ Lysozyme Assay Kit (Invitrogen) according to the manufacturer’s instructions. This fluorescence-based assay monitors the hydrolysis of quenched, fluorescein-labeled *Micrococcus lysodeikticus* cell wall substrate, resulting in an increase in fluorescence proportional to lysozyme activity.

Briefly, reactions were performed in black 96-well microplates in a final volume of 100 *µ*L per well. A DQ™ lysozyme substrate stock (1.0 mg/mL) was prepared in deionized water and diluted in protein buffer (20 mM Tris, 150 mM NaCl, pH 7.5) to generate a 50 *µ*g/mL working suspension. Design 860 protein and wild-type T4 lysozyme were diluted in protein buffer with different concentrations of CaCl_2_. The final concentrations of design 860 and wild-type T4 lysozyme were 500 *µ*M and 1 *µ*M, respectively. A volume of 50 *µ*L of each sample was mixed with 50 *µ*L of substrate working solution to initiate the reaction.

Reactions were incubated at 37 °C, protected from light, for 30 min unless otherwise indicated. Fluorescence was measured using a fluorescence microplate reader with excitation and emission wavelengths set to approximately 494 nm and 518 nm, respectively. Background fluorescence was determined from buffer control wells and subtracted from all measurements.

For comparative analyses, measured lysozyme activities were normalized to the corresponding control condition (group with no Ca^2+^), which was defined as 1.0 for each construct or sample. Relative activities under different Ca^2+^ concentrations were expressed as normalized values (mean ± SD). Statistical significance between treated and control conditions was assessed using appropriate statistical tests as indicated in the figure legends, with significance thresholds denoted as ns (not significant), *P <* 0.05 (*), *P <* 0.01 (**), and *P <* 0.001 (***).

#### A4.5 Crystallization and structure determination of design 860 apo state

Following BoltzDesign (Cho et al., 2025), SwitchCraft excludes cysteine during sequence optimization to avoid unintended disulfide bond formation. Consequently, design 860 contains the C54T and C97A substitutions relative to wild-type T4 lysozyme, in addition to the designed E22W, Y25D, and I29D mutations. Although we were unable to crystallize the full design, we obtained an apo crystal structure of the E22W/I29D/C54T/C97A variant, which lacks the Y25D substitution.

##### Crystallization

Crystals of the T4 lysozyme design 860 variant lacking the Y25D substitution (E22W/I29D/C54T/C97A) were obtained using sitting-drop vapor diffusion. Crystallization drops were prepared by mixing 1 *µ*L of protein solution (8 mg/mL) with 1 *µ*L of reservoir solution containing 0.2 M lithium sulfate, 0.1 M Bis-Tris (pH 5.5), and 25% (w/v) PEG 3350. Drops were equilibrated in HR3-159 Cryschem plates (Hampton Research) at 22 °C. Crystals appeared after 5–7 days and were briefly incubated in reservoir solution supplemented with 30% (v/v) glycerol before flash-freezing in liquid nitrogen.

#### Data collection and structure determination

X-ray diffraction data were collected at the NE-CAT 24-ID-E beamline of the Advanced Photon Source (Argonne National Laboratory) using an EIGER 16M detector at a wavelength of 1.00016 Å. Diffraction data were processed to 2.2 Å resolution using the xia2 pipeline integrated into the beamline’s automated processing platform (Winter, 2010). The final dataset had an *R*_merge_ of 0.298 and was assigned to space group *P* 2_1_2_1_2_1_, supported by molecular replacement and symmetry analysis.

The structure was solved by molecular replacement using Phaser (McCoy et al., 2007) within Phenix (Liebschner et al., 2019), with the wild-type T4 lysozyme structure (PDB ID: 4S0W) as the search model. The model was iteratively built in Coot (Emsley et al., 2010) and refined using Phenix. Final structural quality was assessed using MolProbity (Williams et al., 2018). Data collection and refinement statistics are summarized in Supplementary Table S1.

### A5 Conditionally fluorescent proteins (ATP and SAM)

#### A5.1 Design specification and filtering

Our initial objective was to design ligand-responsive conformational switches independently of the fluorescent reporter, with cpGFP incorporated only after the conformational switches had been generated. To generate switches responsive to SAM and ATP, we specified two molecular states corresponding to the ligand-free (apo) and ligand-bound (holo) conformations. We applied `ContactLoss` in both states to promote intraprotein contacts and maintain structural integrity, `BindingLoss` in the holo state to encourage interactions between the designed protein and its target ligand, and `ConfChangeLoss` across states to promote substantial ligand-dependent conformational rearrangements. A shared sequence was optimized jointly across both states using the standard SwitchCraft optimization procedure (Section A1). Following optimization, we performed multistate sequence redesign using LigandMPNN (Dauparas et al., 2025), tying residue logits at corresponding positions across the apo and holo states to sample a shared sequence compatible with both conformations (Dauparas et al., 2022; Praetorius et al., 2023). The redesigned sequences were then refolded in both states and evaluated using the structural metrics described below.

Across both ligands, we generated 13,858 candidate conformational switches, of which 54 passed structural quality filters requiring effector ipTM *>* 0.8, intraRMSD ≤ 1.5 Å, crossRMSD *>* 3.0 Å, and radius of gyration ≤ 22 Å (Fig. S7). We then modeled the insertion of an EGFP-derived circularly permuted GFP (cpGFP) reporter into these independently designed switches at positions exhibiting the largest backbone dihedral angle changes between the apo and holo states, prioritizing sites where ligand-induced conformational changes could be transmitted to the chromophore environment. The resulting fusion constructs were subsequently refolded and inspected for steric clashes introduced by cpGFP insertion. Following this evaluation, three ATP-responsive and seven SAM-responsive designs were selected for experimental characterization.

#### A5.2 High-throughput cell-free expression screening of fluorescence change in designs

Cell-free protein expression was performed using the NEBExpress Cell-free *E. coli* Protein Synthesis System (New England Biolabs, MA). Each candidate design was appended a 6x HisTag at the C-terminus, converted to a DNA coding sequence, codon-optimized (Twist Bioscience), synthesized by Twist Bioscience, and cloned into a pET vector containing a T7 expression cassette. Protein synthesis reactions were assembled on ice in a total volume of 40 µL per construct, according to the manufacturer’s recommendations, with 250 ng of plasmid DNA added to each reaction. Reactions were incubated at 37 °C for 10 h in a thermocycler, then promptly moved onto ice. For fluorescence readout, 8 µL of each design reaction was added to 92 µL of PBS buffer or PBS buffer containing the target analyte, with final adjusted concentrations of pH-neutralized 100 mM ATP or 10 mM SAM in each well of a clear-bottom black 96 well plate (VWR). Fluorescence was then measured on a microplate reader with excitation at 488 nm, emission collected at 528 nm, and an integration time of over 400 ms. Each design’s fluorescence was calculated after background subtraction using wells containing no-template reactions and PBS with or without analyte.

#### A5.3 Protein expression, purification, and characterization of shortlisted design candidates

Recombinant proteins were produced in BL21(DE3) Competent *E. coli* transformed with the given plasmid vector aforementioned (New England Biolabs, MA). For each 1 L culture, 10 mL of overnight culture was added to LB containing the appropriate antibiotic and grown at 30 °C to an OD of 0.4-0.6. Expression was induced with 1 mM IPTG, and cultures were shaken at 18 °C for 24 h. Cells were then pelleted at 5,000 × g for 20 min, resuspended in 20 mL of wash buffer (50 mM Tris, 500 mM NaCl, 5 mM imidazole), and frozen at −80 °C.

After thawing, pepstatin (1 µM), leupeptin (1 µM), lysozyme (1 mg/mL), and TCEP (1 mM) were added. The suspension was mixed at 4 °C for 1 h, frozen and thawed again, and diluted with an additional 20 mL of wash buffer. Cells were sonicated on ice for 12 bursts of 10 s, with 1 min between bursts. The lysate was clarified at 25,000 × g for 30 min, and the supernatant was incubated with washed affinity resin (Takara) at 4 °C for one hour. The resin was washed twice with wash buffer, and protein was eluted with elution buffer (50 mM Tris, 500 mM NaCl, 150 mM imidazole). Elution was then concentrated and purified further through size-exclusion on an FPLC with pH neutral PBS as the running buffer. Finally, elution fractions are assessed by SDS-PAGE gel electrophoresis. Eluted proteins were concentrated and further purified by size-exclusion chromatography using PBS as the running buffer. Fractions with an estimated purity >90%, as assessed by SDS–PAGE, were pooled, and protein concentrations were measured using a BCA assay (Thermo).

For fluorescence characterization, 100 µL reactions were prepared in clear-bottom black 96-well plates (VWR), containing final concentrations of 1× PBS, 1 µM protein, and ATP or SAM at the indicated concentrations. Ligands were added from pH-adjusted stock solutions. Fluorescence was measured with excitation at 488 nm, emission at 528 nm, and an integration time of 1,000 ms.

## Supplementary Figures

**Figure S1.**
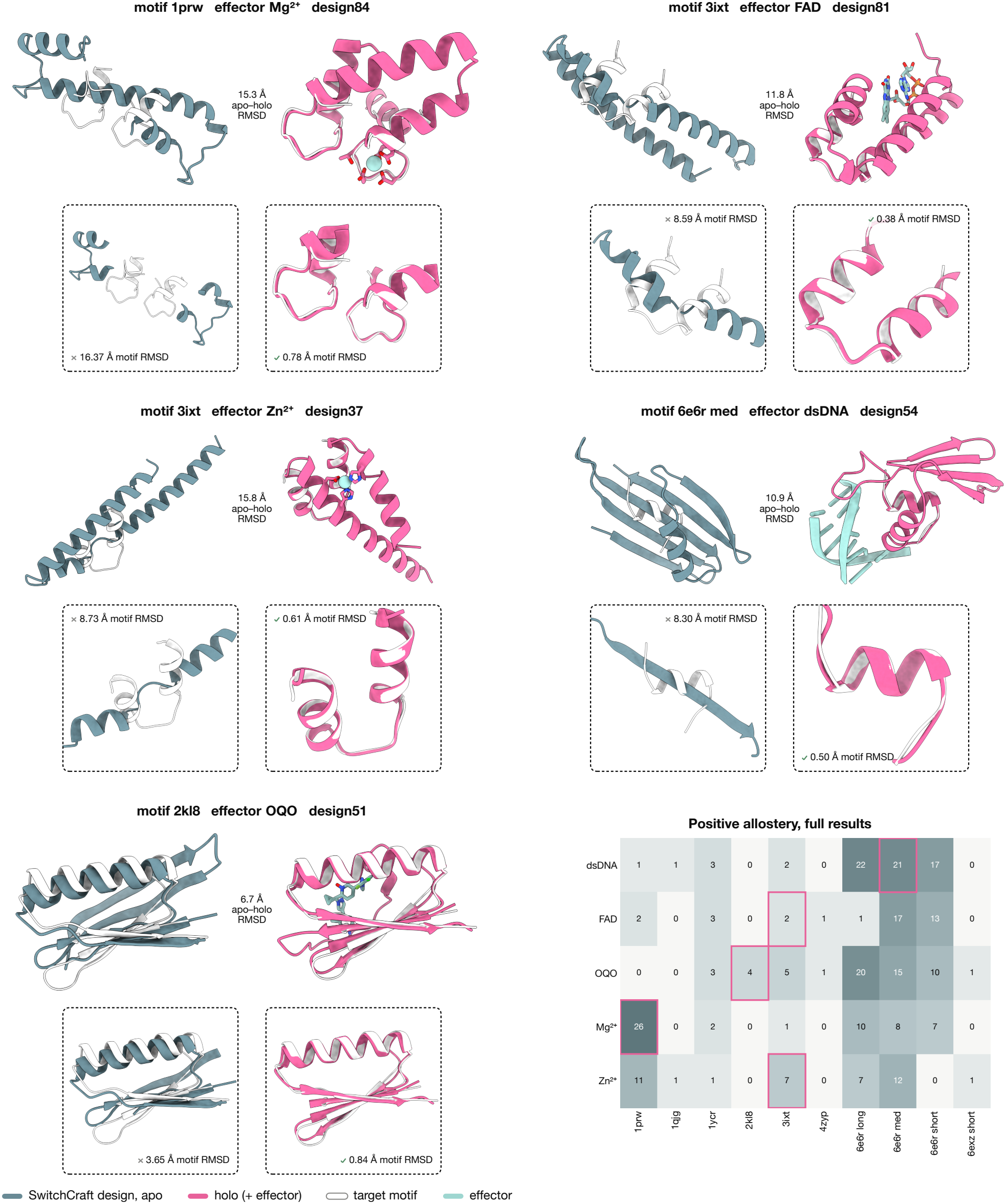
SwitchCraft designs for positive allostery. Positive allostery requires the target motif to be correctly scaffolded in the effector-bound (holo) state and disrupted in the effector-free (apo) state. Predicted apo and holo structures are shown for five representative motif–effector combinations (Mg^2+^, FAD, Zn^2+^, dsDNA, and OQO). Designs are shown in teal (apo) and pink (holo), with target motifs and effectors indicated in the legend. Annotated RMSDs quantify the conformational change between states and agreement with the target motif in each state. Heatmap summarizes successful designs across all tested motif–effector combinations.

**Figure S2.**
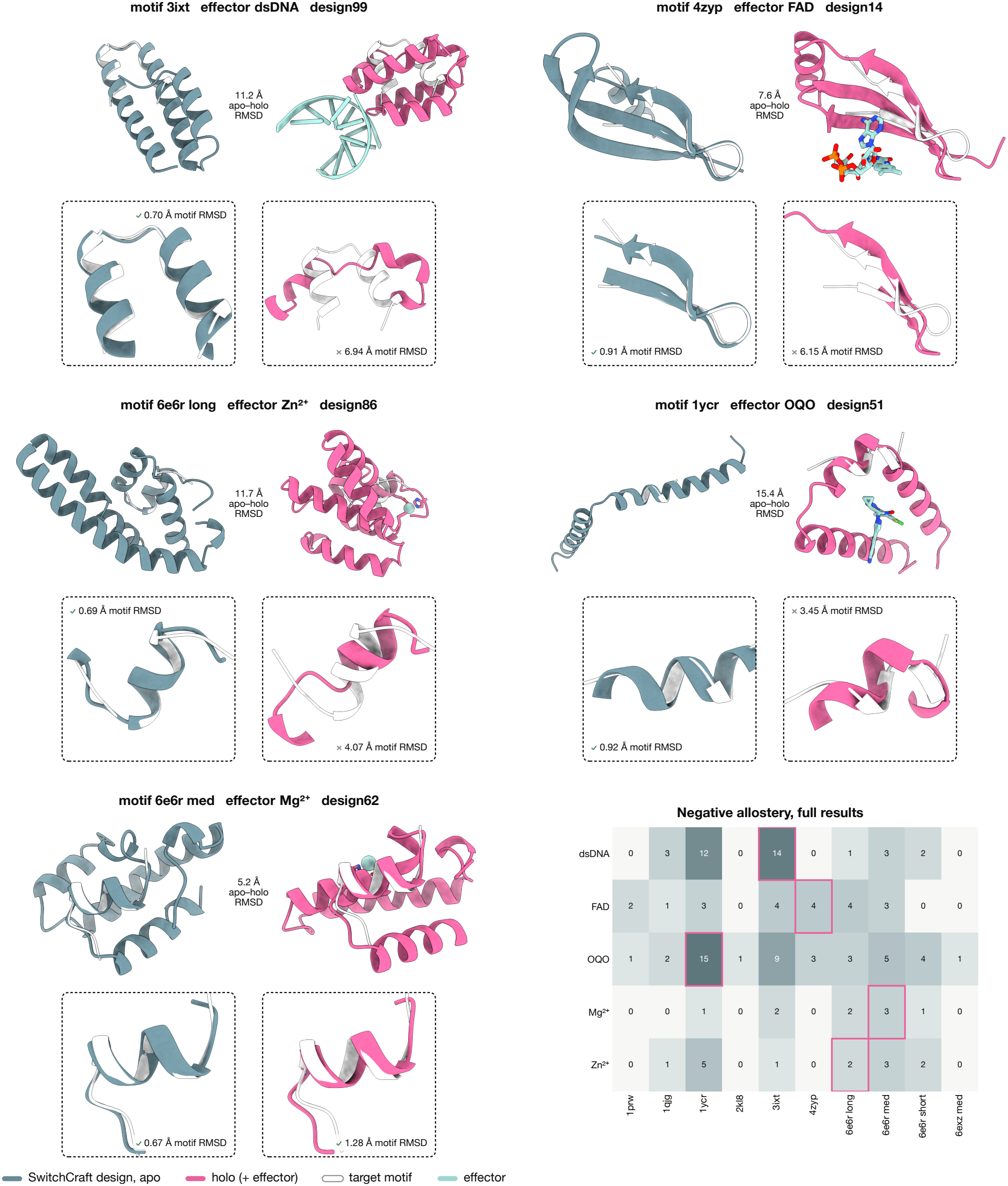
SwitchCraft designs for negative allostery. Negative allostery requires the target motif to be correctly scaffolded in the apo state and disrupted in the holo state. Predicted structures are shown for five representative motif–effector combinations (dsDNA, FAD, Zn^2+^, OQO, and Mg^2+^). Colors and RMSD annotations follow Fig. S1. Heatmap summarizes successful designs across all motif–effector combinations, with highlighted cells corresponding to the illustrated examples.

**Figure S3.**
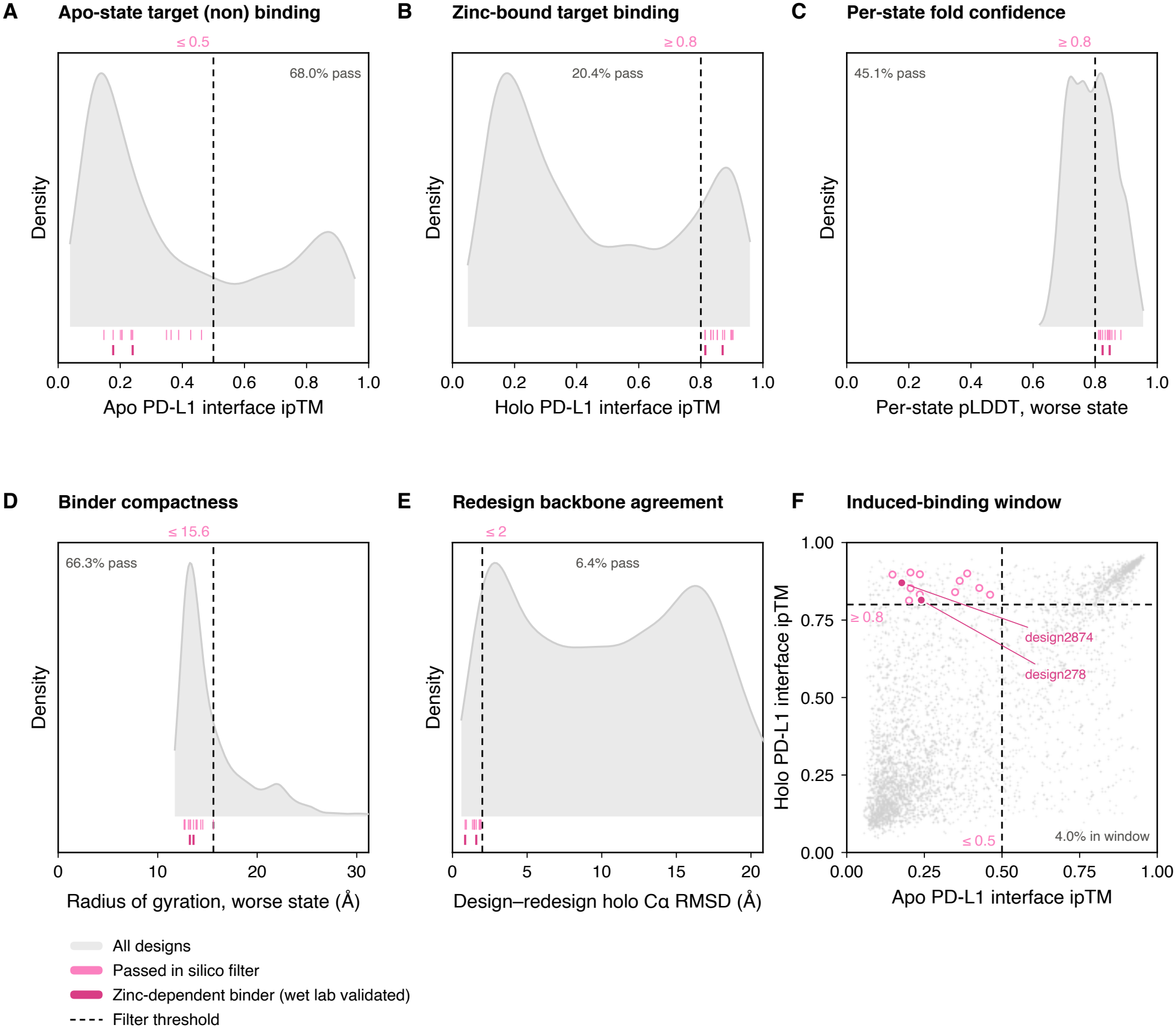
Computational screening of zinc-dependent PD-L1 binders. **A** Apo-state PD-L1 interface ipTM, filtering for lack of binding without zinc. **B** Holo-state PD-L1 interface ipTM, filtering for binding in the presence of zinc. **C** Minimum per-state pLDDT. **D** Maximum per-state radius of gyration. **E** Holo-state backbone RMSD between designed and redesigned structures. **F** Joint distribution of apo- and holo-state PD-L1 interface ipTM, highlighting the desired zinc-dependent binding regime and two experimentally validated binders (design2874 and design278). Dashed lines indicate filter thresholds. Gray indicates all designs, light pink the 13 experimentally tested, and dark pink the two successful designs.

**Figure S4.**
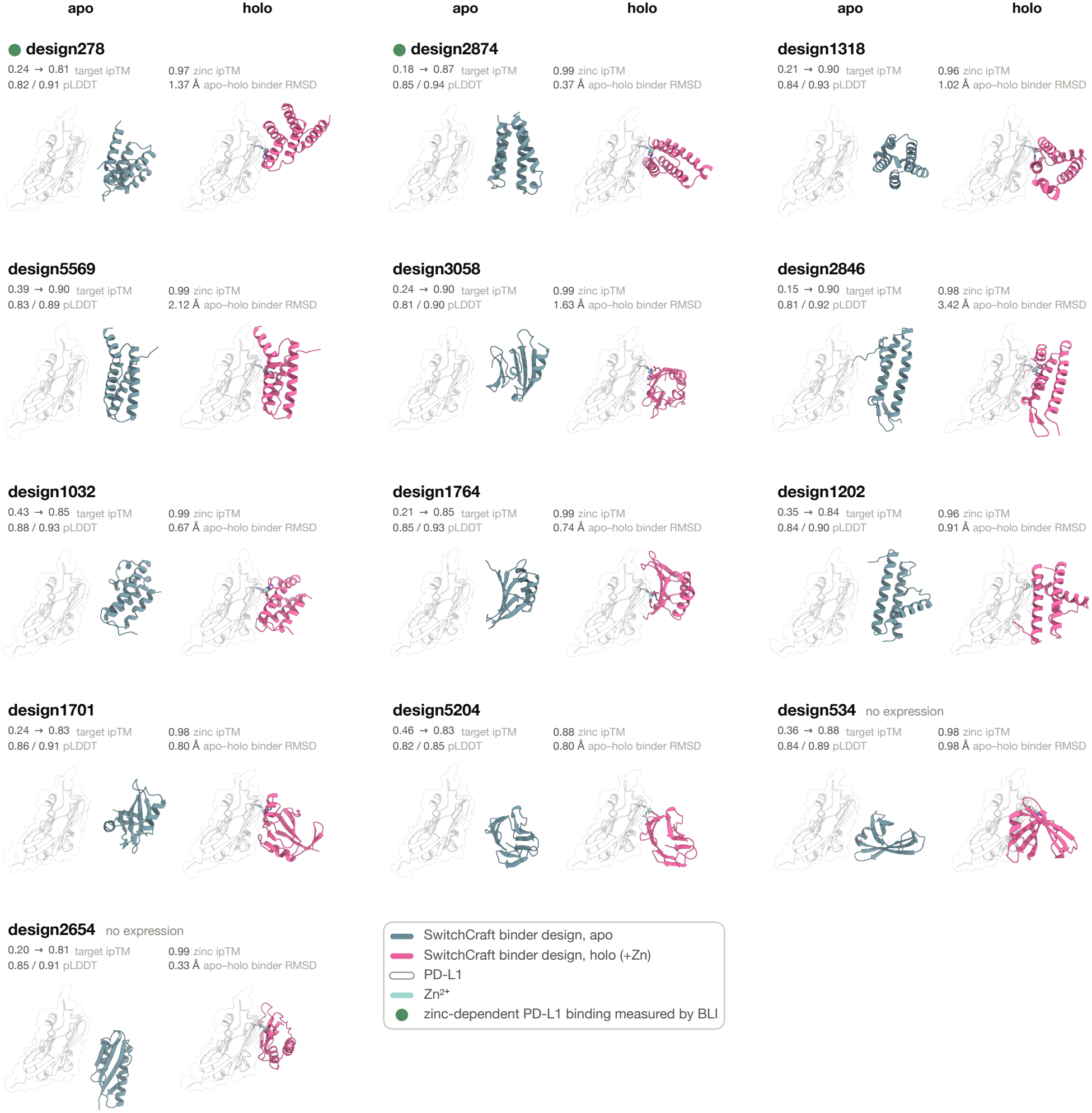
Predicted structures of experimentally tested zinc induced PD-L1 binders. Predicted apo and zinc-bound structures of all 13 designs selected for testing. Binders are shown in blue (apo) and pink (holo), with PD-L1 in light gray and zinc ions in teal. Each design is annotated with apo/holo target-interface ipTM, zinc-interface ipTM, per-state pLDDT, and apo–holo binder RMSD. Green circles identify the two successful binders (design278 and design2874), with their experimentally measured binding affinities indicated.

**Figure S5.**
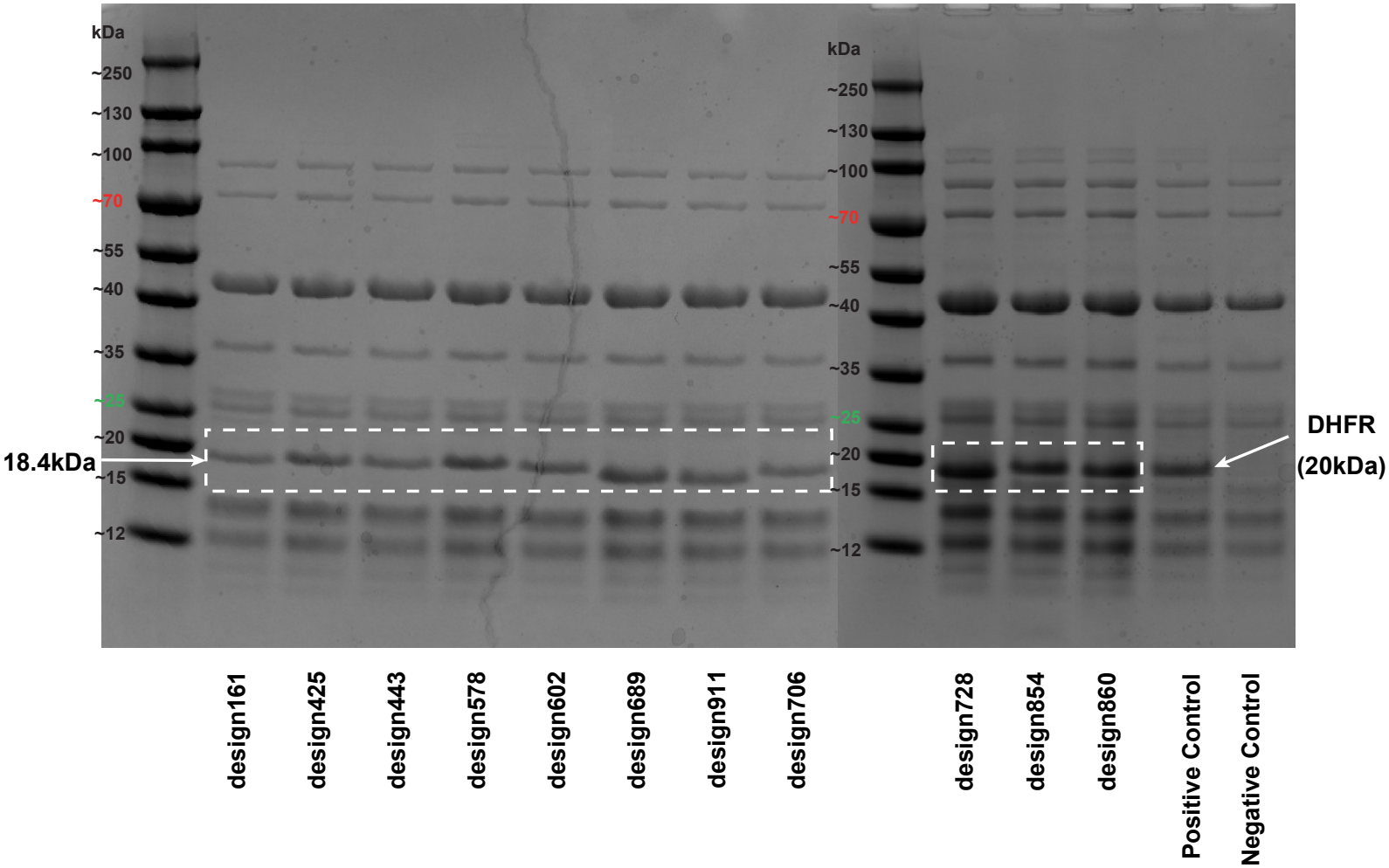
Expression of SwitchCraft-designed T4 lysozyme variants. SDS–PAGE analysis of the 11 experimentally tested lysozyme designs following cell-free protein expression. Bands at the expected molecular weight indicate successful expression of the designed variants.

**Figure S6.**
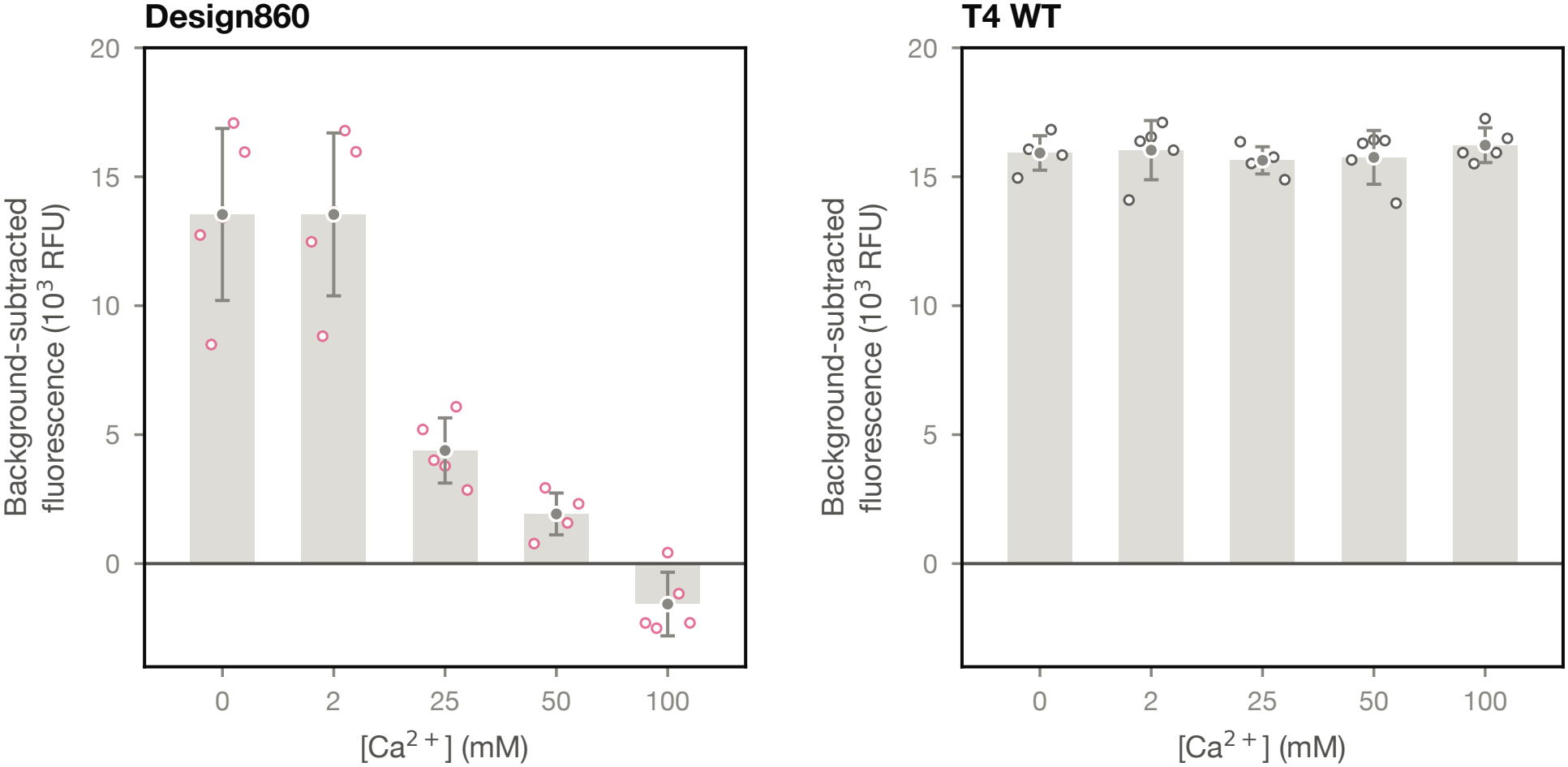
Background-subtracted fluorescence measurements. Background-subtracted fluorescence across Ca^2+^ concentrations for purified design 860 and WT T4 lysozyme.

**Figure S7.**
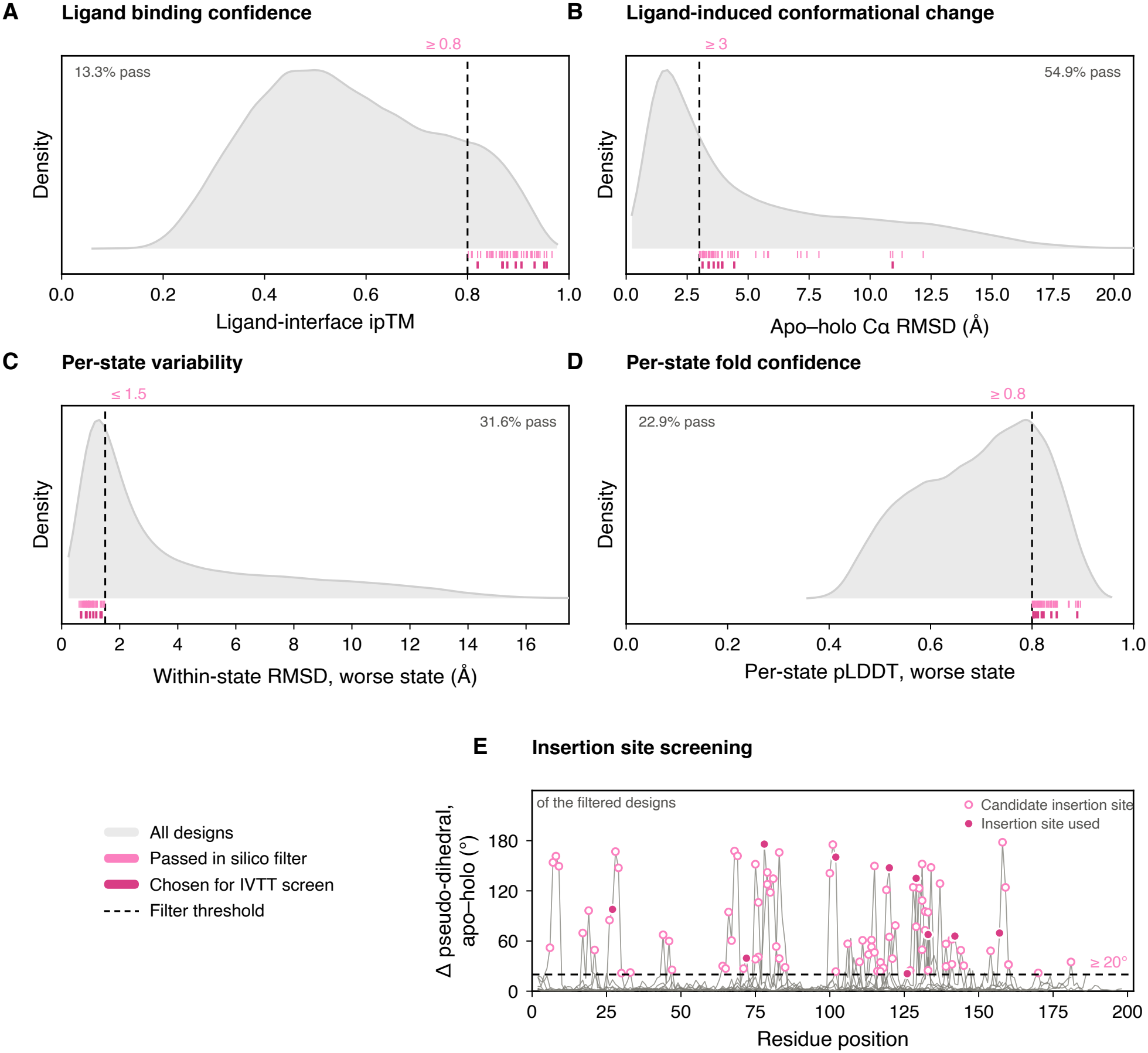
Computational screening of ligand-responsive conformational switches for fluorescence modulation. Distributions of predicted structural metrics across computationally evaluated SAM- and ATP-responsive SwitchCraft designs. **A** Ligand binding confidence. **B** Apo–holo C*α* RMSD, measuring the magnitude of ligand-induced conformational change. **C** Within-state RMSD, measuring structural consistency across predictions of each state. **D** Minimum per-state pLDDT, measuring confidence in the predicted apo and holo structures. Gray distributions represent all evaluated designs, light pink marks indicate designs passing the computational filters, and dark pink marks highlight designs selected for IVTT screening. **E** Predicted apo–holo backbone pseudo-dihedral angle changes across candidate cpGFP insertion positions in filtered designs.

**Figure S8.**
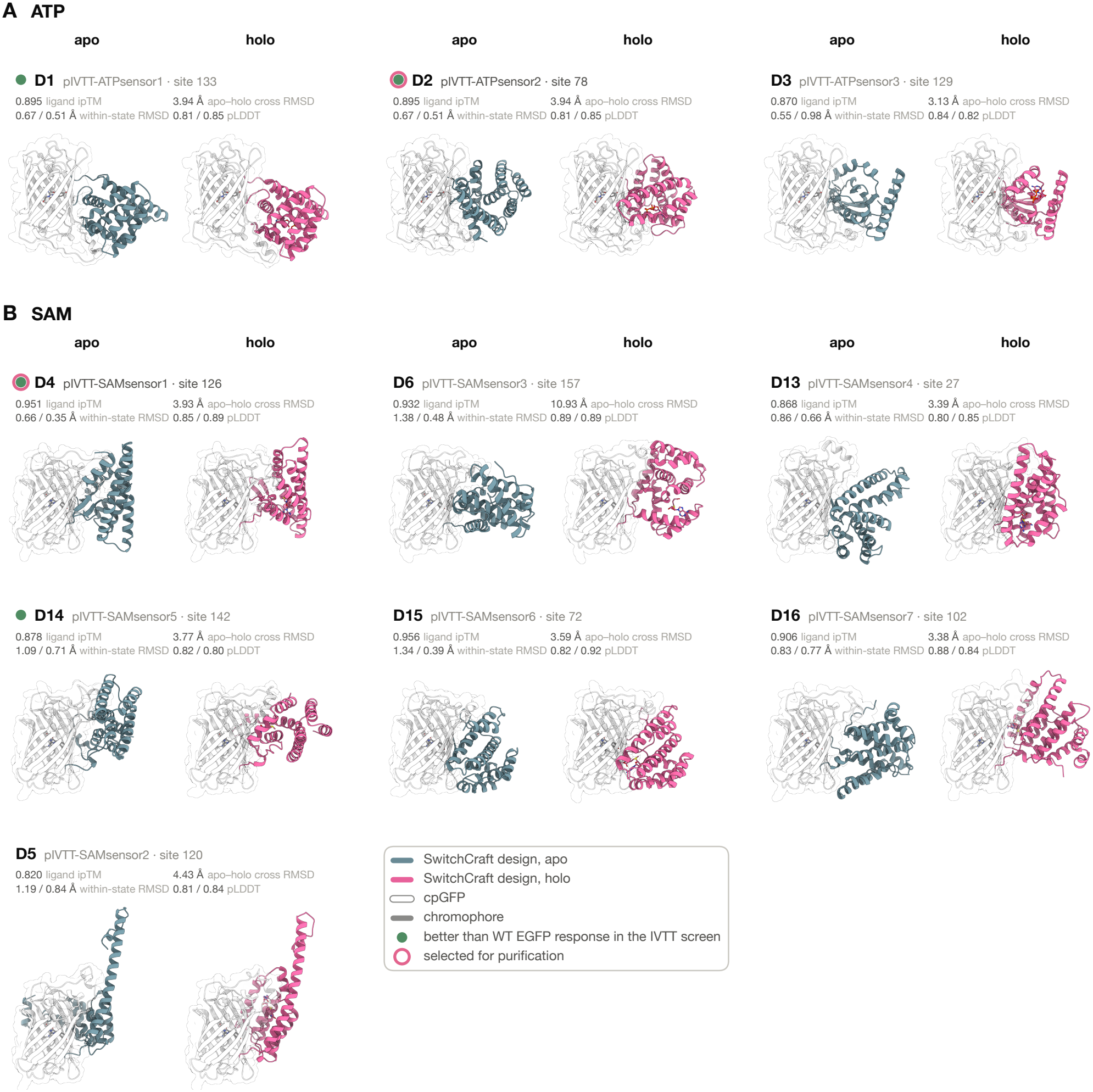
Predicted structures of experimentally screened ligand-responsive fluorescence modulators. **A** Predicted apo and holo structures of ATP-responsive constructs. **B** Predicted apo and holo structures of SAM-responsive constructs. SwitchCraft-designed domains are shown in blue-gray (apo) and pink (holo), with cpGFP in light gray. Each construct is annotated with its insertion position, predicted ligand ipTM, apo–holo cross RMSD, within-state RMSD, and pLDDT. Green indicate designs exhibiting a stronger fluorescence response than WT EGFP in the initial IVTT screen, while pink circles identify constructs selected for further purification and fluorescence dose-response characterization (Fig. 4D,G).

**Figure S9.**
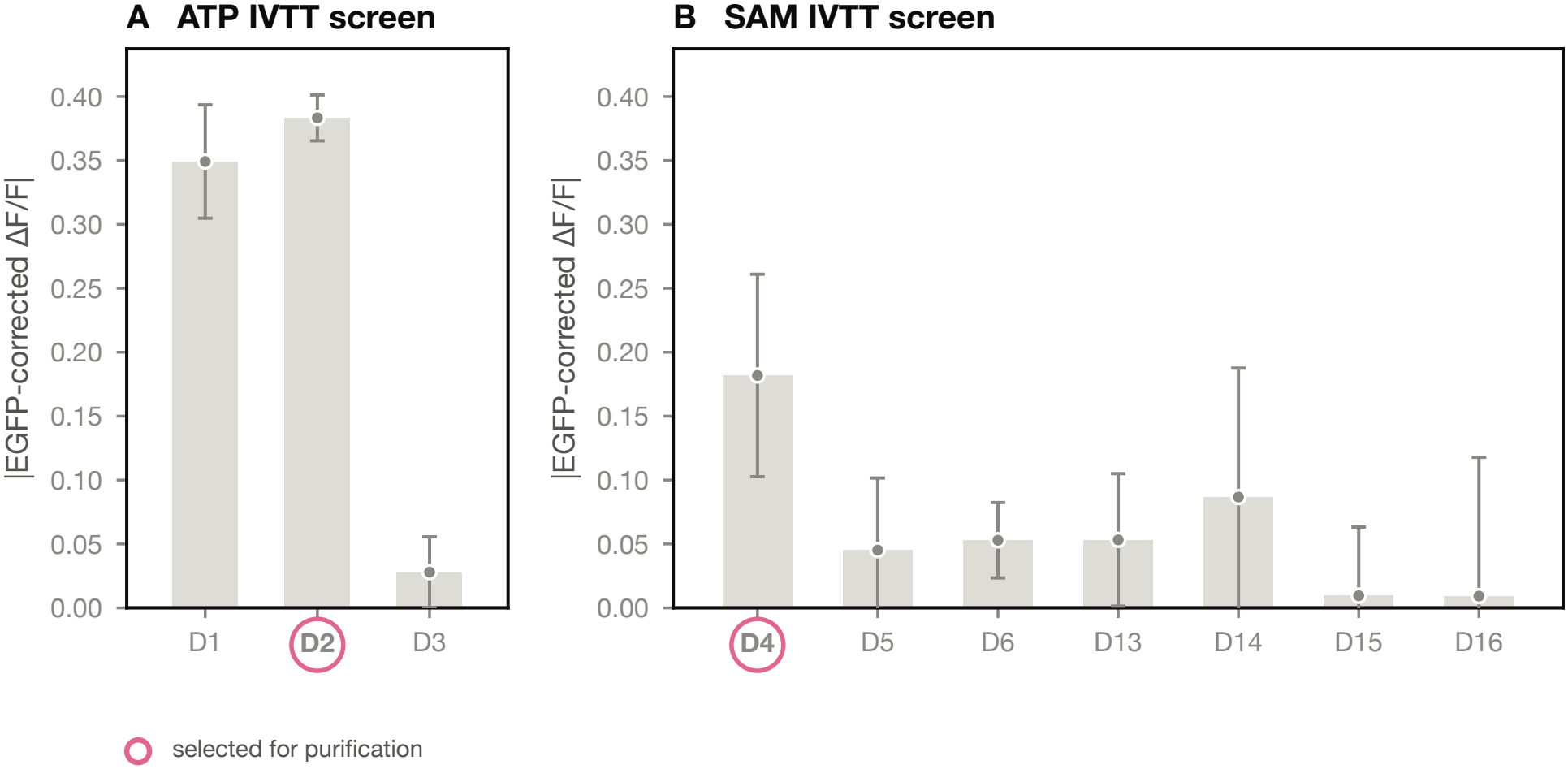
Initial IVTT fluorescence screening of ligand-responsive cpGFP fusion constructs. **A** ATP-responsive constructs (D1–D3). **B** SAM-responsive constructs (D4–D6 and D13–D16). Bars show the magnitude of the fluorescence change, |Δ*F/F* |, following ligand addition. Responses were normalized to the corresponding WT EGFP control to account for ligand-dependent changes in fluorescence unrelated to the designed switch. Error bars indicate standard deviations across replicates. Pink circles indicate constructs selected for subsequent purification and fluorescence response characterization shown in Fig. 4D,G.

**Figure S10.**
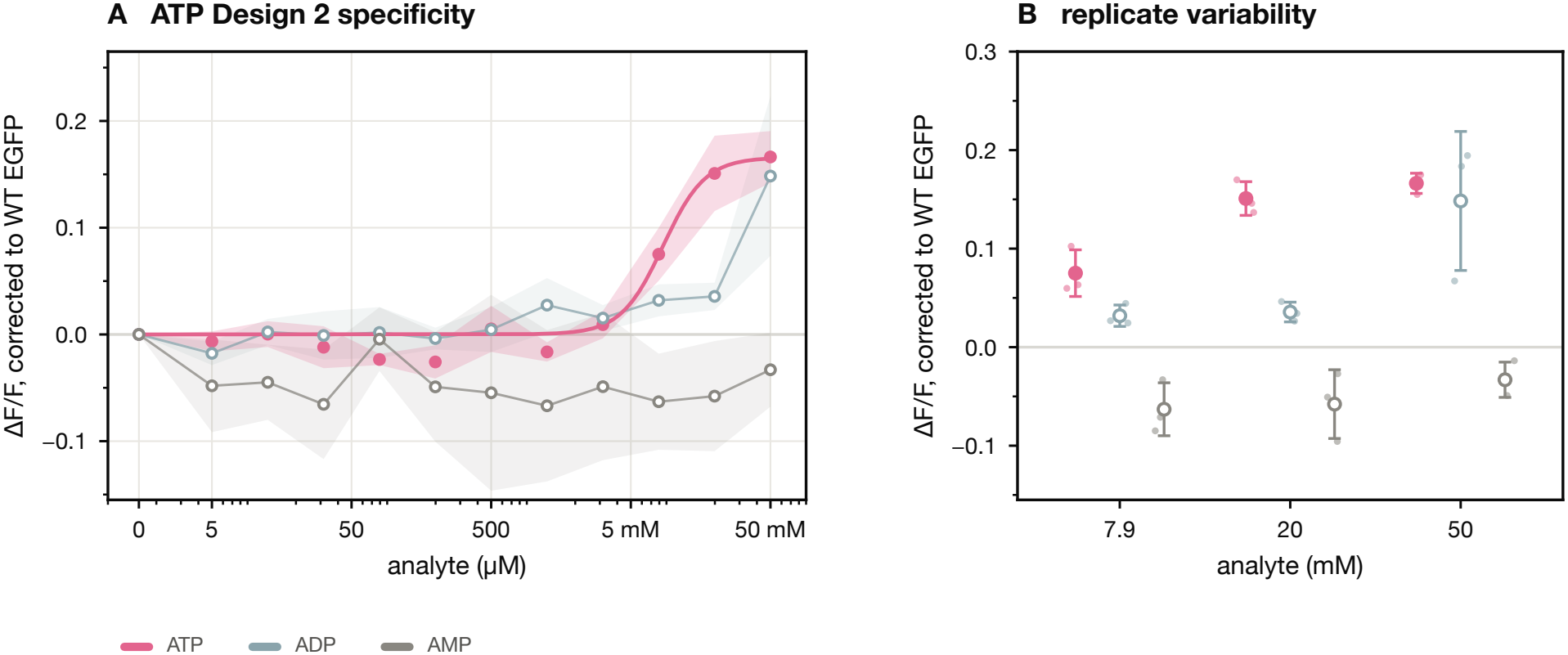
ATP Design 2 specificity. **A** EGFP-corrected fluorescence responses (Δ*F/F*) across increasing concentrations of ATP, ADP, and AMP. **B** Replicate-level fluorescence responses at higher nucleotide concentrations, illustrating experimental variability. ATP produces a larger fluorescence response than ADP or AMP at intermediate concentrations, while ADP exhibits substantial variability at the highest concentration tested.

## Supplementary Tables

**Table S1.**
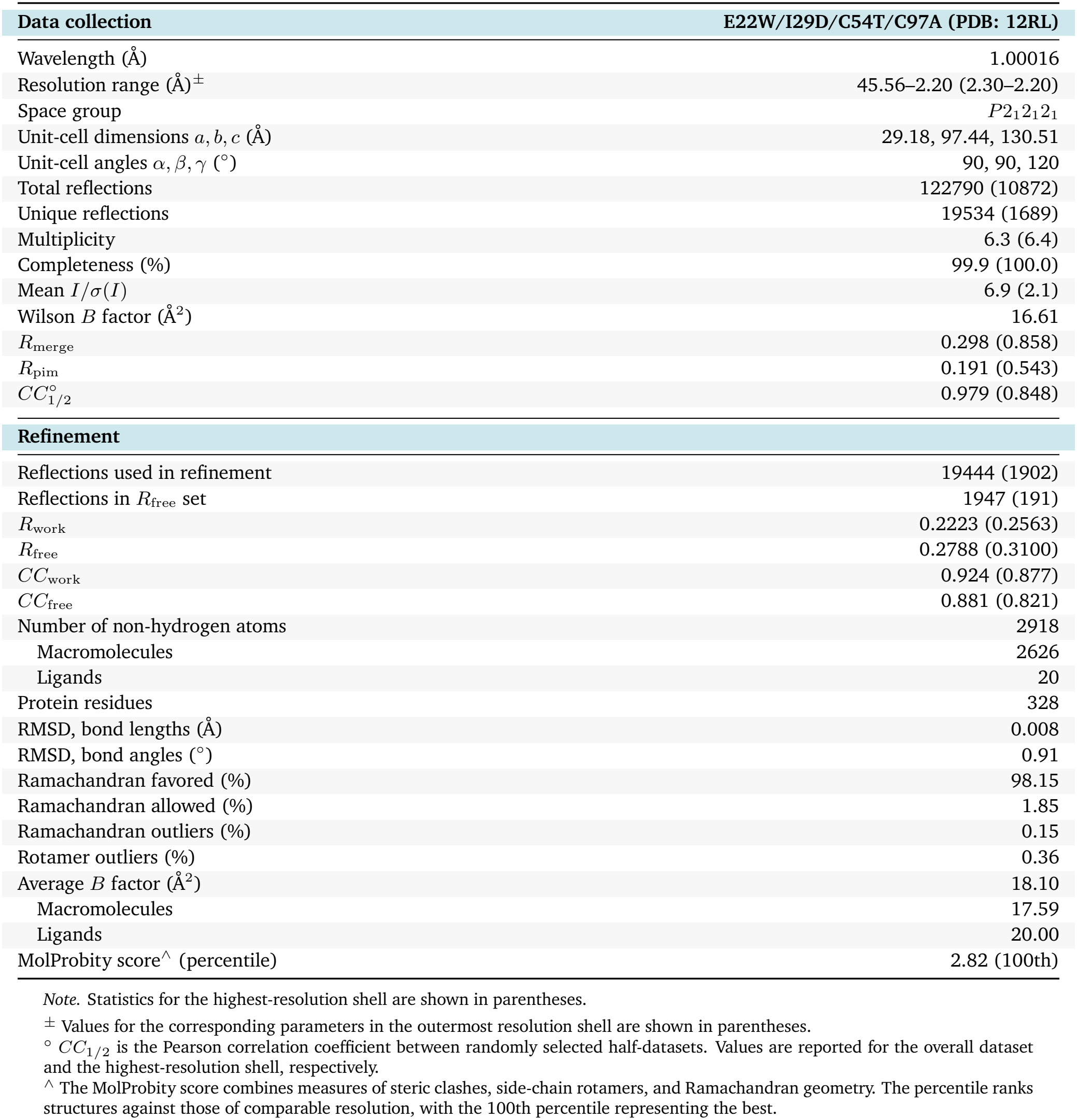
X-ray crystallographic data collection and refinement statistics for the T4 lysozyme E22W/I29D/C54T/C97A variant.

| **Data collection** | **E22W/I29D/C54T/C97A (PDB: 12RL)** |
|---|---|
| Wavelength (Å) | 1.00016 |
| Resolution range (Å)<sup>±</sup> | 45.56–2.20 (2.30–2.20) |
| Space group | *P*2<sub>1</sub>2<sub>1</sub>2<sub>1</sub> |
| Unit-cell dimensions *a*, *b*, *c* (Å) | 29.18, 97.44, 130.51 |
| Unit-cell angles *α*, *β*, *γ* (°) | 90, 90, 120 |
| Total reflections | 122790 (10872) |
| Unique reflections | 19534 (1689) |
| Multiplicity | 6.3 (6.4) |
| Completeness (%) | 99.9 (100.0) |
| Mean *I*/*σ*(*I*) | 6.9 (2.1) |
| Wilson *B* factor (Å<sup>2</sup>) | 16.61 |
| *R*<sub>merge</sub> | 0.298 (0.858) |
| *R*<sub>pim</sub> | 0.191 (0.543) |
| *CC*<sub>1/2</sub><sup>∘</sup> | 0.979 (0.848) |
| **Refinement** |  |
| Reflections used in refinement | 19444 (1902) |
| Reflections in *R*<sub>free</sub> set | 1947 (191) |
| *R*<sub>work</sub> | 0.2223 (0.2563) |
| *R*<sub>free</sub> | 0.2788 (0.3100) |
| *CC*<sub>work</sub> | 0.924 (0.877) |
| *CC*<sub>free</sub> | 0.881 (0.821) |
| Number of non-hydrogen atoms | 2918 |
| Macromolecules | 2626 |
| Ligands | 20 |
| Protein residues | 328 |
| RMSD, bond lengths (Å) | 0.008 |
| RMSD, bond angles (°) | 0.91 |
| Ramachandran favored (%) | 98.15 |
| Ramachandran allowed (%) | 1.85 |
| Ramachandran outliers (%) | 0.15 |
| Rotamer outliers (%) | 0.36 |
| Average *B* factor (Å<sup>2</sup>) | 18.10 |
| Macromolecules | 17.59 |
| Ligands | 20.00 |
| MolProbity score<sup>∧</sup> (percentile) | 2.82 (100th) |

*Note.* Statistics for the highest-resolution shell are shown in parentheses.
<sup>±</sup> Values for the corresponding parameters in the outermost resolution shell are shown in parentheses.
<sup>∘</sup> *CC*<sub>1/2</sub> is the Pearson correlation coefficient between randomly selected half-datasets. Values are reported for the overall dataset and the highest-resolution shell, respectively.
<sup>∧</sup> The MolProbity score combines measures of steric clashes, side-chain rotamers, and Ramachandran geometry. The percentile ranks structures against those of comparable resolution, with the 100th percentile representing the best.

